# The demographic cost of dietary specialization

**DOI:** 10.64898/2026.12.03.771053

**Authors:** Pierre Lesturgie, Maël Le Gouellec, Pascaline Chifflet-Belle, Simon J. Brandl, Zoé Delecambre, Jordan M. Casey, Valeriano Parravicini, Stefano Mona

## Abstract

Whether ecological specialization compromises long-term demographic stability remains debated. While trophic generalists may buffer environmental fluctuations by exploiting diverse resources, specialists may benefit from relying on stable ones. We combined population genomics estimates of demographic stability with gut-content DNA metabarcoding estimates of niche breadth across 40 reef fish species. Demographic stability was positively associated with niche breadth, underscoring that more generalist species are less prone to local extinction and support community persistence. This framework helps deciphering the relationship between trophic niche and extinction vulnerability, highlighting the role of dietary generalism in maintaining stable populations across evolutionary times despite environmental changes.

---

Understanding why some species persist over evolutionary timescales while others go extinct remains a fundamental challenge in ecology and evolutionary biology. The breadth of resources exploited by a species, often referred to as trophic niche breadth, has been proposed as an important determinant of species vulnerability ^1^. Specialists may exhibit lower demographic stability than generalists because their dependence on a narrower range of resources can limit colonization success and increase local extinction risk ^2^, making them more vulnerable to environmental changes ^1,3^. Generalists are also expected to exhibit greater morphological and genetic variation ^4–6^ and to possess greater adaptive potential to face environmental changes ^3^. Accordingly, the *Specialist-Generalist Variation Hypothesis* (SGVH) predicts that specialists should display lower genetic diversity ^7^, which can be due to greater fluctuations in population effective size ^8,9^, and reduced gene flow due to more scattered distributions ^7^ than generalist species. However, specialization on abundant and stable resources may reduce vulnerability, suggesting that niche breadth alone may not predict demographic stability. Accordingly, the debate on whether generalism or specialization drive species vulnerability to extinction remains unresolved, with empirical evidence favouring either higher genetic diversity in niche generalists ^7,10–13^ specialists ^14,15^, or neither ^16^. These discrepancies may partly arise from the arbitrary binary discretization of the niche breadth spectrum into specialist and generalist categories ^1^ as adopted in most of the studies ^7,10–15^, which can potentially alter their direction depending on how categories are defined. Recent advances in DNA metabarcoding now allow dietary niche breadth to be quantified at finer taxonomic resolution, providing an opportunity to investigate specialization along a continuous gradient rather than through discrete categories. Yet, to our knowledge, no study has jointly quantified niche breadth and long-term demographic stability across a broad range of species to test the SGVH along a continuous specialization gradient.

Here, we coupled a large nuclear genomic dataset with gut-content DNA metabarcoding to investigate the relationship between trophic niche breadth and long-term demographic stability in 40 coral reef fish species (511 individuals across 14 families) sampled around Mo’orea, French Polynesia (**Figure S1**, **Table S1**).

Nuclear genomic DNA was sequenced using a Target Gene Capture protocol ^17^ that amplifies and sequences homologous loci across species. Based on hundreds to thousands of Single Nucleotide Polymorphisms (SNPs) per species (**Table S1**), we computed several metrics of long-term demographic stability (see methods for details on stability indices). We further computed the phylogenetic diversity (PD) of prey taxon and their richness (R) as direct measures of niche breadth. These were calculated for the 40 species from the COI or 18S *amplicon sequence variants* (ASVs) of fish gut content metabarcoding dataset of ^18^. Bayesian linear models were used to relate genetic indices to niche breadth (models *mod_NW_*). To control for potential confounding factor, we then extended *mod_NW_* into two mixed-effects models: one accounting for fish body size as a random effect (*mod_NW-S_*), and another one accounting for both body size and known diet category as random effects (*mod_NW-S-D_*). Estimates under the best model were selected via approximate leave-one-out cross-validation.

Irrespective of the marker, niche breadth index and model complexity, we found that broader trophic niche is consistently associated with greater long-term demographic stability. Examining niche breadth with COI profiles, both genetic diversity estimates (based either on the mean pairwise difference *θ_π_* or on the number of segregating sites *θ_w_*) decreased with increasing PD, with moderate support (posterior probability of the slope being negative *P* = 0.85, for *θ_w_* and *P* = 0.76 for *θ_π_* **Figure 1** & **Table S2**). Conversely, we found a robust and positive correlation between PD and Tajima’s *D*, with the latter growing from negative values toward 0 (typical of a constant demography) when increasing PD (*P=*0.98). Thus, according to Tajima’s *D*, generalists are more likely to display historical demographic stability. The finding of Tajima’s *D* approaching to 0 is even more remarkable when considering that values above 0 would have suggested a depart from stability^19^. To investigate this relationship in more detail, we devised four demographic stability indices based on (1) the distance of the observed *Site Frequency Spectrum* (SFS) to that expected under a constant population scenario (*d_SFS_*); (2) the distance of the *θ* variation through time inferred by the *stairwayplot* ^20^ to the *θ* estimated under the hypothesis of constant demography (*d_θ_*); (3) the ratio of the modern to ancestral *θ* inferred by the *stairwayplot* (*r_θ_*); and (4) the absolute sum of slopes between time intervals of the *θ* trajectory inferred by the *stairwayplot* (*f_θ_*). All demographic stability indices were positively correlated with PD (*P* ranging from 0.96 to 1, **Figure 1** & **Table S2**). Because COI metabarcoding may underrepresent algal dietary components ^21^, potentially biasing estimates of trophic niche breadth in herbivorous fishes, we repeated the analyses using this marker after excluding herbivorous species to assess the robustness of our results. Trends were similar (**Table S2**, **Figure S2**) highlighting the robustness of the COI marker to the inclusion of herbivorous consumer species. These striking results suggest that more generalist species populations are more stable along historical times.

**Figure 1.**
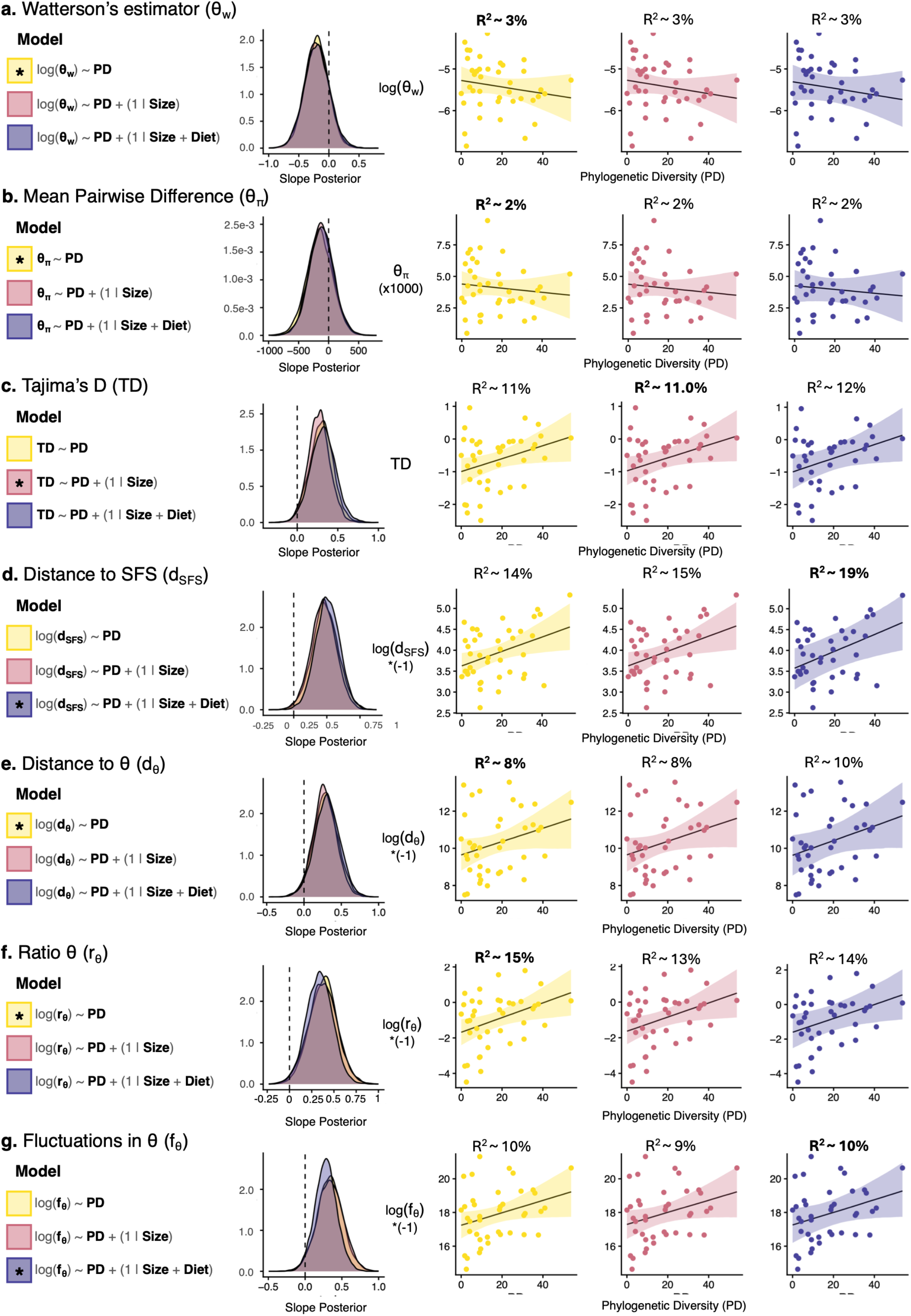
Bayesian Linear models relating genetic indices and phylogenetic diversity (PD) when using COI marker on all the sampled species (n=40). Each row represents a genetic index, *a: θ_w_* estimator based on segregating sites*; b*: *θ_π_* estimator based on the mean pairwise difference; *c*: Tajima’s D; *d*: *d_SFS_*, the distance of the observed *Site Frequency Spectrum* to that expected under a constant population scenario; *e*: *d_θ_*, the distance of the *θ* variation through time inferred by the *stairwayplot* to the *θ* estimated under the hypothesis of constant demography; *f* : *r_θ_*,the ratio of the modern to ancestral *θ* inferred by the *stairwayplot*; *g*: *f_θ_*, the absolute sum of slopes between time intervals of the *θ* trajectory inferred by the *stairwayplot*. The four columns represent from left to right: i) the posterior distribution of the slope between genetic index and PD for *mod_NW_* (yellow) *mod_NW-S_* (red) and *mod_NW-S-D_* (purple); and the regression lines between the genetic index and PD under ii) *mod_NW_*; iii) *mod_NW-S_*, and iv) *mod_NW-S-D_*. The asterisk in the legend boxes indicates the most accurate model as estimated by the leave-one-out procedure. Posterior distributions are scaled by their maximum absolute value for comparative purposes. The marginal Bayesian R2 is indicated above each regression plot.

This interpretation remained consistent across **(1)** marker choice, **(2)** niche breadth index, and **(3)** the complexity of the linear model, supporting our conclusion that trophic niche breadth is associated with population stability. Estimates derived from the COI and 18S datasets were similar (**Table S2**, **Figure S3**), although COI performed better, likely because its finer-scale resolution allowed more precise assignment of prey categories and, therefore, a more detailed description of the trophic niche ^21,22^. Similarly, substituting R for PD yielded very similar trends (**Table S2, Figures S4-S6**), albeit with weaker correlations for the 18S dataset. Since PD incorporates phylogenetic distance between ASV in the gut content, it is generally considered a more comprehensive measure of biodiversity than R ^23^. Consequently, the greater robustness of our inferences based on PD strengthens the reliability of our interpretations. Lastly, estimates were unaffected by the choice among *mod_NW_*, *mod_NW-S_* and *mod_NW-S-D_* models (**Table S2**) as indicated by their consistently overlapping posterior distributions (**Figures 1, S2-S6**).

Our study highlights a positive relationship between historical demography stability and trophic niche breadth, corroborating the theoretical expectations that a broader niche is associated to higher persistence and buffers species against environmental changes ^1–3,7^. Under the SGVH, genetic diversity is expected to be greater for generalists ^7^ which could be explained by more stable population sizes through time ^8,9^. Yet, genetic diversity estimates (*θ_π_* and *θ_w_*) tended to be negatively associated with trophic niche width, although posterior distributions indicated considerable uncertainty in the direction and magnitude of these relationships (**Figures 1, S2-S6**). We argue that the relationship between genetic diversity and demographic fluctuations can be difficult to evaluate. For instance, an increase in genetic diversity can be observed following the reconnection of two populations that were formerly isolated ^24^. Notably, specialists could undergo frequent, strong local bottlenecks followed by re-connection. This scenario would predict higher genetic diversity than the extinction-recolonization cycles model ^2,7^, hence explaining the higher-than-expected genetic diversity. Overall, indices based on the SFS and inferred population trajectory through time from the SFS are more directly related to demographic trends than genetic diversity estimates, and the fact that they correlate with niche width strengthens confidence in our interpretation. Our results prompt caution when directly interpreting genetic diversity estimates in relation to ecological functioning and conservation and demonstrate the necessity of coupling diversity estimators with more detailed indicators of population demographic history, such as the SFS and SFS-based models.

This study holds broad ecological, evolutionary and conservation significance by establishing a novel framework that : i) quantitatively tests the relationship between historical demography and niche width; ii) integrates indices of demographic stability with standard estimates of genetic diversity; and iii) leverages high-resolution information from a multi-species dataset including population genomics and DNA gut content metabarcoding analyses, to move beyond previous qualitative and arbitrary assessments of niche breadth ^7,10–15,25^. Our results highlight the power of combining population genetics with a detailed assessment of ecological traits to test relationships between ecological and evolutionary dynamics in a diverse assemblage. Our approach can be extended to different ecosystems, providing a powerful toolbox to interpret and forecast the stability of diverse species assembly. In addition, extending our dataset to other sampling locations in the Indo-Pacific would allow us to further test biogeographic theories and the SGVH by relating migration and colonization dynamics to dietary generalism ^2,26^.

Our study provides strong evidence of greater demographic stability related to dietary niche breadth across a coral reef fish assemblage. Generalist species might undergo fewer demographic fluctuations through evolutionary time and therefore might be less prone to local extinctions than specialists, providing a quantitative approach to define ecosystem stability. We highlight the value of integrating population genomics with fine-scale assessments of ecological traits to better understand the links between evolutionary processes and ecological strategies, with potential implications for species’ responses to environmental change. However, we note that our first attempt focusing on a single community should be extended to multiple neighbouring communities. This will allow to account for population structure when estimating demographic stability and genetic diversity, ultimately enhancing our understanding of species and communities’ extinction risk.

## Material and Methods

### Sampling, Sequencing and de novo assembly

527 individuals belonging to 43 species were sampled around Moorea, French Polynesia and DNA was extracted from fin clips using QIAGEN DNeasy Blood and Tissue Kit (QIAGEN, Germany) following the manufacturer’s indications (see ^18^ for collection and extraction). We then followed a Target Gene Capture protocol ^17,27^. DNA was first PCR-amplified and libraries were prepared following a capture protocol using a myBaits hybridization capture kit (Arbor Bioscience, USA), targeting a set of 4434 autosomal regions homologous across ray finned fishes ^28^. Libraries were then re-amplified and sequenced using a paired end approach (150bp reads) on an Illumina NovaSeq 6000 sequencer.

The Target Gene Capture protocol not only allows us to sequence the targeted regions (i.e., the exons) but also the flanking regions (i.e., introns). Therefore, to increase the number of Single Nucleotide Polymorphisms (SNPs) for downstream analyses, we developed a pipeline to perform a species-specific *de novo* reference assembly from the sequenced reads. After quality checking *fastq* files, reads were trimmed using TrimGalore-0.6.5 ^29^. We randomly selected two individuals per species to assemble reference contigs and to check for consistency a posteriori. Each assembly was completed using SPAdes-3.15.4 ^30^, with the reference baits used as guide for the assembly (*--trusted-contigs* argument). The following parameters were used: *--careful* (limit the number of mismatches and short indels in the assemblies); *--cov-cutoff* 10 (coverage > 10 to ensure sufficient coverage for the assembled sites and thus increase the robustness of the assemblies). Each assembly was then aligned to the reference set of baits used for the capture experiment using *nucmer* function in the mummer-4.0.0beta2 package ^31^ to keep only known targeted loci. The minimum size threshold for considering two sequences identical was set to *–mincluster=40* to match homologous loci even in divergent species to the one used for baits design (*Oreochromis niloticus*).

Reads were mapped against the reference contigs obtained for each species using bwa-mem algorithm ^32^. Duplicates were removed using *MarkDuplicates* in Picard ^33^. Variant calling was performed for each species separately using GATK ^34^ by keeping all sites (using the *–all-sites* flag in GenotypeGVCFs). We applied filters following GATK’s hard filtering best practices (https://gatk.broadinstitute.org/) and discarded indels. Depth was additionally filtered at the genotype level using custom R scripts, with a lower bound of always *depth*=10 and a higher bound depending on the per genotype distribution of coverage extracted using VCFtools (https://vcftools.github.io) with the *--geno-depth* flag. Genotypes that were outside the boundaries of the filter value were attributed a missing value.

### Phylogeny

To compute a phylogenetic tree, we first sampled one individual with a low rate of missing data for each of the 43 species. To obtain a joint variant calling, trimmed reads were mapped against the baits used in the capture protocol. The joint variant calling was performed following the same workflow used on the individual species in which the reference was built with the SPAdes-3.15.4 algorithm. We removed i) sites with a depth of coverage below 10 or above 200; ii) sites with more than 20% of missing data; iii) loci with less than 10 SNPs. Finally, we wrote a Phylip file for each locus (i.e., partition) using *vcf2phylip.py* software ^35^. To infer the phylogeny, we used the IQ-TREE v.2.2.2.6 ^36^ pipeline. We allowed each locus to have its own phylogenetic tree but restrained the number of independent substitution rate parameters by applying the same values to loci selected for the identical most likely substitution model (using *-p* and *-model TESTMERGE* options, resulting in 41 different partitions). A consensus tree was then estimated and branch support evaluated using 10,000 *ultra-fast* bootstraps (see Supplementary Material for results).

### Genetic diversity and demographic indices

Two species were removed from the dataset due to insufficient sample size (*Cantherhines sandwichiensis* and *Epibulus insidiator*, respectively *n*=3 and *n*=4) and a third one was removed because no metabarcoding data was available (*Chlorurus spilurus*). For the remaining 40 species, all sites with missing data were removed, resulting in per-species variant calling files (VCFs) including monomorphic sites and SNPs. We computed genetic summary statistics using custom R scripts from the resulting filtered datasets. We first calculated the folded *site frequency spectrum* (SFS). The mean pairwise difference ^37^ (*θ_π_*), Watterson’s estimator of genetic diversity ^38^ (*θ_w_*) and the Tajima’s *D* ^19^ were directly computed from the SFS, and *θ_π_* and *θ_w_* were both standardized by the total number of sites (i.e., monomorphic sites included). We then fed the SFS to the *stairwayplot* software ^20^, a non-parametric model inferring variations in genetic diversity through time (*θ*), directly proportional to the variation in the coalescence rate. When the population under investigation is isolated and panmictic (random mating), the temporal variation of the coalescence rate is only a function of the variation in effective size through time. More generally, the variation of the coalescence rate depends on the whole set of historical events experienced by the population (i.e., migrations, population divergence, admixture, extinction-recolonization) ^39^. The *θ* trajectory can therefore be interpreted as a proxy of demographic fluctuations and complexity, and it is considered as such in the following indices. We used a mutation rate of μ = 2e-9 mutations per site per generation for all species (in the range of ^40,41^).

Under the standard coalescent model (a panmictic population of constant size), the SFS is expected to be flat when transformed as in ^42^ (hereafter referred to as *norm-SFS*). Similarly, the *stairwayplot* reconstructed from such *SFS* is expected to display no variation through time of the coalescence rate. Consequently, and in addition to standard summary statistics, we computed four indices expected to reflect deviations from the constant expectations of the *norm-SFS* and the genetic diversity (*θ*) trajectory inferred by the *stairwayplot*:

1. The standardized Euclidian distance between the observed folded *norm-SFS* and the expected folded *norm-SFS* under a constant demographic model: *d_SFS_* = 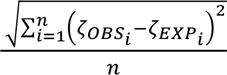, where *ζ_OBSi_* and *ζ_EXPi_* respectively represent the observed and expected transformed values of class *i*. Folded spectra have *n* classes, with *n* equal to the number of diploid individuals;
2. The standardized Euclidian distance between the value of *θ* through time reconstructed by the *stairwayplot* and the *θ* estimated assuming a panmictic constant population size from the observed 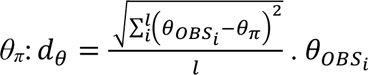 represents the value of *θ* in each time interval (*l*), where time was discretized in *l* intervals of 10 generations (a trade-off between computational time and resolution) and *θ* values were averaged within each of them.
3. Ratio between the ancestral (i.e., at the time to the most recent common ancestor of the sample, T_MRCA_ ) and modern *θ* estimated by the *stairwayplot*: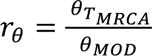;
4. Fluctuations in the *stairwayplot*, as assessed by computing the sum of absolute slopes between each time interval 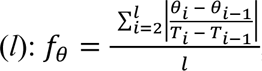;

Because of the reduced accuracy of the *stairwayplot* in reconstructing coalescence rate in recent or very old times ^43,44^ the most recent 100 generations as well as those older than 85% of the estimated *T_MRCA_* were removed from the analyses.

### Niche Width

We used the COI and 18S gut content metabarcoding datasets from ^18^, containing dietary information on 271 species and including for COI and 18S respectively 10,389,624 and 37,505,691 Amplicon Sequence Variants (ASVs), which is a fine-scale approximation for prey items. For both molecular markers, we used the following workflow: (1) we filtered the ASV dataset to keep only those found in the 40 species in this study; (2) we extracted the COI sequences and aligned them using DECIPHER v.3.0.0 ^45^ R package; (3) we fed the aligned sequences to FastTree v2.1.11 https://github.com/morgannprice/fasttree to infer a consensus tree; and (4) based on this tree, we calculated the phylogenetic diversity (PD) and ASV richness (R) using the *picante* v1.8.2 R package ^46^. As a sanity check, because sample size could affect R and PD, we also built an additional dataset for which we computed PD on a subset of 7 individuals (the lowest sample size) per species, using the COI marker.

### Linear modelling

We ran a set of 126 Bayesian linear models using the R package *brms* ^47^ to test the direct effect of niche width indices (PD and R) on genetic indices (*θ_π_*, *θ_w_*, *TD*, *d_SFS_*, *d_θ_*, *r_θ_*, *f_θ_*) using either COI or 18S marker. We also investigated a COI dataset subset without herbivorous (*n*=34) as the COI can detect unequally algas and animals to check for consistency. To account for confounding factors, we tested whether the signals could co-vary with body size and diet, which were extracted from the database of ^48^. For each index, niche width index and molecular marker, we tested three models. (1) ***mod_NW_*** represents the simplest model with only the niche width index as a response variable: “GI ∼ NWI_MK_”, with GI being the genetic index and NWI_MK_ the niche width index (NWI) computed from the MK molecular marker. (2) ***mod_NW-S_*** corresponds to ***mod_NW_*** to which we added *size* as random effect around the intercept: “GI ∼ NWI_MK_ + (1 | Size)”. (3) ***mod_NW-S-D_*** corresponds to ***mod_NW-S_*** to which we added *diet* as random effect around the intercept: “GI ∼ NWI_MK_ + (1 | Size + Diet)”. For each model, we performed 10,000 MCMC total iterations, with a burn-in of 2,000, a thinning of 4 and a normal prior N(0,1) (weakly informative) on the slope. The analysis was repeated four times to check for convergence leading to an effective sample size of almost 8,000. Variables *θ_w_, d_SFS_, d_θ_, r_θ_* and *f_θ_* were log-transformed prior to modelling to fit a gaussian distribution. For each triplet of model, we finally estimated the most accurate one using the Leave-One-Out procedure. Note that demographic indices estimates were multiplied by (−1) to correspond to a stability index rather than an instability index. An additional set of 21 models were run using the COI marker (all individuals) for PD computed with a sample of 7 individuals. Results were similar to the models with the PD computed with all individuals (**Figure S7**).

## Acknowledgments

We are grateful to the genotoul bioinformatics platform Toulouse Occitanie (Bioinfo Genotoul, https://doi.org/10.15454/1.5572369328961167E12), to the HPC resources of the SACADO MeSU platform at Sorbonne Université (https://sacado.sorbonne-universite.fr/mesu/), for providing computational and storage resources that have contributed to the research results reported in this publication.

## Author contributions

Conceptualization: P.L., S.M. Data Curation: P.L. Formal analysis: P.L., M.L.G. Funding Acquisition: S.M. Investigation: P.L. Methodology: P.L., M.L.G., P.C.B. Resources: S.M., V.P. J.M.C., Software: P.L., M.L.G. Validation: P.L., S.M., V.P. Visualization: P.L. Supervision: S.M. Writing – original draft: P.L., V.P., S.M. Writing – review and editing: P.L. M.L.G., S.J.B, Z.D., J.M.C., V.P., S.M. All authors gave final approval for publication.

## Data availability statement

The raw Target Gene Capture data generated in this study will be available on NCBI/ENA upon acceptance. All raw DNA metabarcoding sequence data used in this study are deposited in the NCBI Sequence Read Archive under BioProject PRJNA1522544, and individual BioSample and SRA run accessions for all sequencing libraries of species used in this study are provided in Data S1.

