## Supplementary Material for "The demographic cost of dietary specialization"

#### Supplementary Results

*Phylogeny*

The phylogeny (here displayed with 20% of missing data) was performed on 1239 loci that were merged into 41 partitions after model selection and merging step performed using IQTREE v2. All branches were supported by more than 78% bootstrapped values. *Eviota* species formed a paraphyletic group with *Eviota infulata* estimated as an outgroup to *Paragobiodon modestus*, *Pleurosicya labiata* and the three remained sampled *Eviota* species (Figure S1).

### Supplementary Tables

### Supplementary Figures

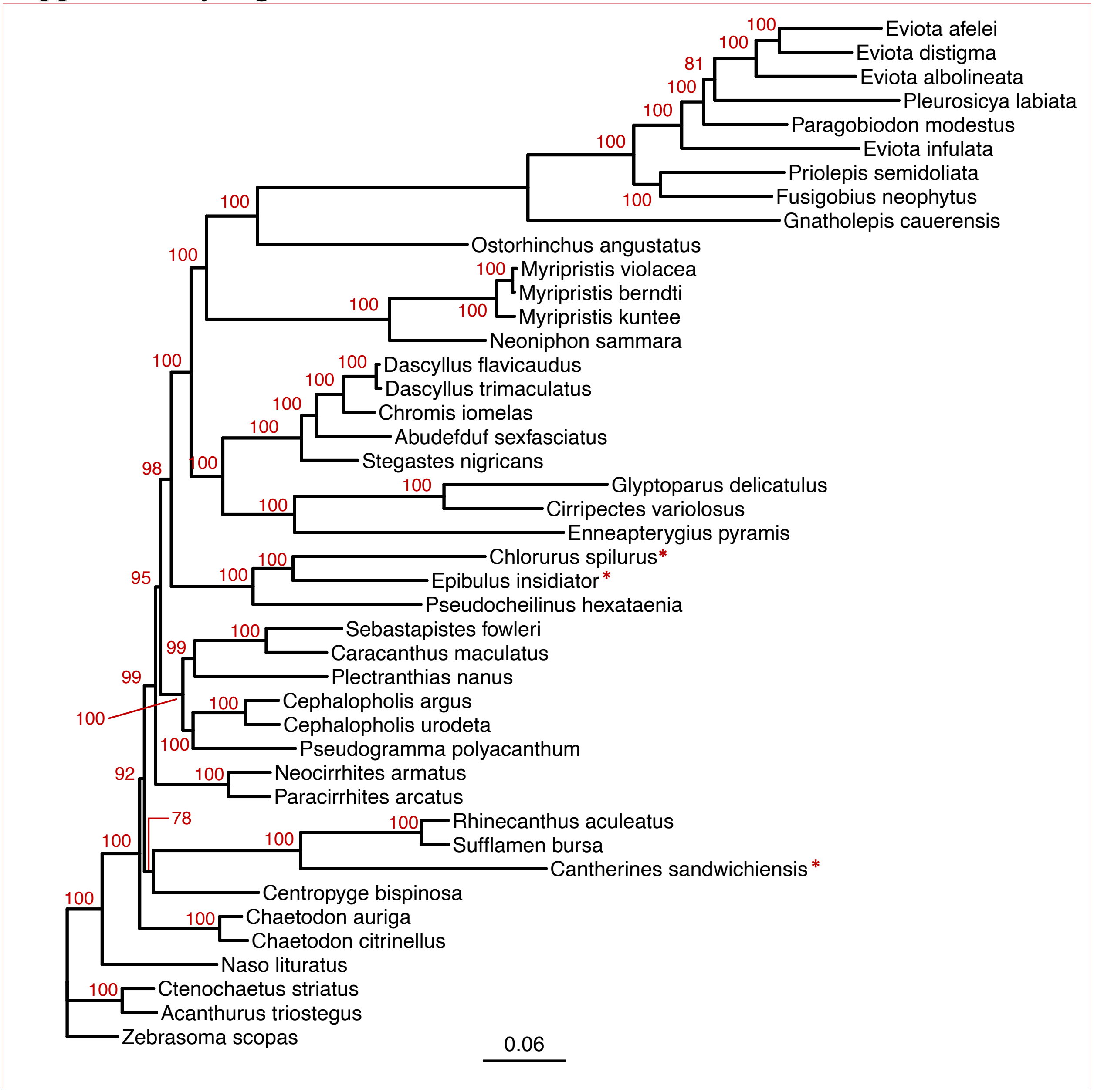


**Figure S1.** Phylogenetic tree of the 43 species, with the red asterisk indicating the three species not included in the linear models (see methods). Values in red above nodes represent the percentage of branch support calculated from 10,000 ultra-fast bootstrap iterations.

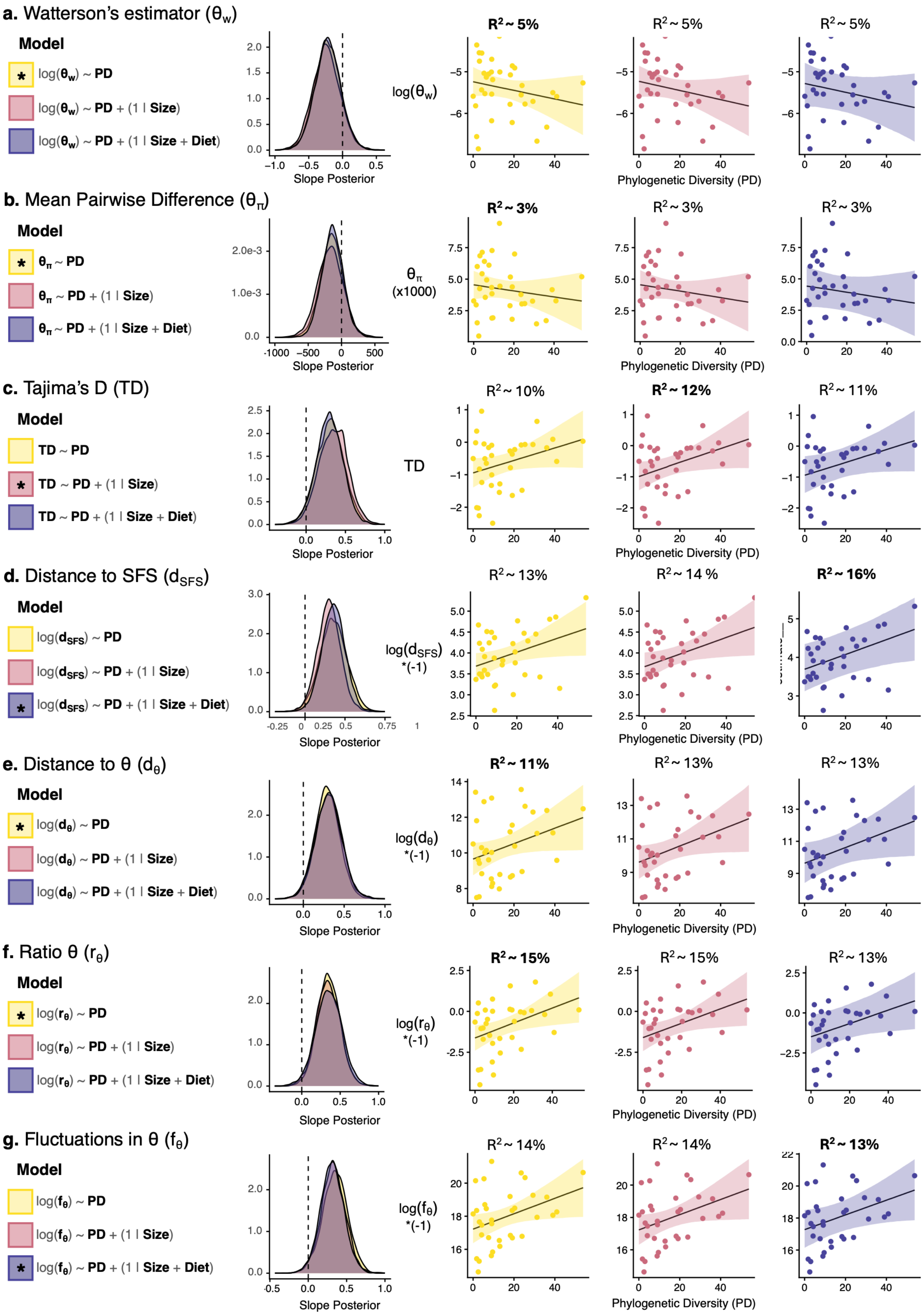

**a.** Watterson's estimator ($\theta_w$)
**Model**
* $\log(\theta_w)$ ~ **PD**
$\log(\theta_w)$ ~ **PD** + (1 | **Size**)
$\log(\theta_w)$ ~ **PD** + (1 | **Size** + **Diet**)
0.0 0.5 1.0 1.5 2.0
−1.0 −0.5 0.0 0.5
Slope Posterior
$\log(\theta_w)$
**$R^2$ ~ 5%**
−5 −6
0 20 40
$R^2$ ~ 5%
−5 −6
0 20 40
$R^2$ ~ 5%
−5 −6
0 20 40
Phylogenetic Diversity (PD)

**b.** Mean Pairwise Difference ($\theta_\pi$)
**Model**
* $\theta_\pi$ ~ **PD**
$\theta_\pi$ ~ **PD** + (1 | **Size**)
$\theta_\pi$ ~ **PD** + (1 | **Size** + **Diet**)
0.0 1.0e-3 2.0e-3
-1000 −500 0 500
Slope Posterior
$\theta_\pi$ (x1000)
**$R^2$ ~ 3%**
2.5 5.0 7.5
0 20 40
$R^2$ ~ 3%
2.5 5.0 7.5
0 20 40
$R^2$ ~ 3%
0.0 2.5 5.0 7.5
0 20 40
Phylogenetic Diversity (PD)

**c.** Tajima's D (TD)
**Model**
**TD** ~ **PD**
* **TD** ~ **PD** + (1 | **Size**)
**TD** ~ **PD** + (1 | **Size** + **Diet**)
0.0 0.5 1.0 1.5 2.0 2.5
0.0 0.5 1.0
Slope Posterior
TD
$R^2$ ~ 10%
−2 −1 0 1
0 20 40
**$R^2$ ~ 12%**
−2 −1 0 1
0 20 40
$R^2$ ~ 11%
−2 −1 0 1
0 20 40
Phylogenetic Diversity (PD)

**d.** Distance to SFS ($d_{SFS}$)
**Model**
$\log(d_{SFS})$ ~ **PD**
$\log(d_{SFS})$ ~ **PD** + (1 | **Size**)
* $\log(d_{SFS})$ ~ **PD** + (1 | **Size** + **Diet**)
0.0 1.0 2.0 3.0
-0.25 0 0.25 0.5 0.75 1
Slope Posterior
$\log(d_{SFS})$ *(-1)
$R^2$ ~ 13%
2.5 3.0 3.5 4.0 4.5 5.0
0 20 40
$R^2$ ~ 14 %
2.5 3.0 3.5 4.0 4.5 5.0
0 20 40
**$R^2$ ~ 16%**
3 4 5
0 20 40
Phylogenetic Diversity (PD)

**e.** Distance to θ ($d_\theta$)
**Model**
* $\log(d_\theta)$ ~ **PD**
$\log(d_\theta)$ ~ **PD** + (1 | **Size**)
$\log(d_\theta)$ ~ **PD** + (1 | **Size** + **Diet**)
0.0 1.0 2.0
0.0 0.5 1.0
Slope Posterior
$\log(d_\theta)$ *(-1)
**$R^2$ ~ 11%**
8 10 12 14
0 20 40
$R^2$ ~ 13%
9 11 13
0 20 40
$R^2$ ~ 13%
9 11 13
0 20 40
Phylogenetic Diversity (PD)

**f.** Ratio θ ($r_\theta$)
**Model**
* $\log(r_\theta)$ ~ **PD**
$\log(r_\theta)$ ~ **PD** + (1 | **Size**)
$\log(r_\theta)$ ~ **PD** + (1 | **Size** + **Diet**)
0.0 1.0 2.0
0.0 0.5 1.0
Slope Posterior
$\log(r_\theta)$ *(-1)
**$R^2$ ~ 15%**
-2.5 0.0 2.5
0 20 40
$R^2$ ~ 15%
-2.5 0.0 2.5
0 20 40
$R^2$ ~ 13%
−2.5 0.0 2.5
0 20 40
Phylogenetic Diversity (PD)

**g.** Fluctuations in θ ($f_\theta$)
**Model**
$\log(f_\theta)$ ~ **PD**
$\log(f_\theta)$ ~ **PD** + (1 | **Size**)
* $\log(f_\theta)$ ~ **PD** + (1 | **Size** + **Diet**)
0.0 1.0 2.0
-0.5 0.0 0.5 1.0
Slope Posterior
$\log(f_\theta)$ *(-1)
$R^2$ ~ 14%
16 18 20
0 20 40
$R^2$ ~ 14%
16 18 20
0 20 40
**$R^2$ ~ 13%**
16 18 20 22
0 20 40
Phylogenetic Diversity (PD)

**Figure S2. Bayesian Linear models relating genetic indices and phylogenetic diversity (PD) when using COI marker subset for herbivorous species (n=34).** Each row represents a genetic index, ***a**:* $\theta_w$ estimator based on segregating sites*;* ***b***: $\theta_\pi$ estimator based on the mean pairwise difference; ***c***: Tajima’s D; ***d***: $d_{SFS}$, the distance of the observed *Site Frequency Spectrum* to that expected under a constant population scenario; ***e***: $d_\theta$, the distance of the $\theta$ variation through time inferred by the *stairwayplot* to the $\theta$ estimated under the hypothesis of constant demography; ***f*** : $r_\theta$,the ratio of the modern to ancestral $\theta$ inferred by the *stairwayplot*; ***g***: $f_\theta$, the absolute sum of slopes between time intervals of the $\theta$ trajectory inferred by the *stairwayplot*. The four columns represent from left to right: i) the posterior distribution of the slope between genetic index and PD for $mod_{NW}$ (yellow) $mod_{NW-S}$ (red) and $mod_{NW-S-D}$ (purple); and the regression lines between the genetic index and PD under ii) $mod_{NW}$; iii) $mod_{NW-S}$, and iv) $mod_{NW-S-D}$. The asterisk in the legend boxes indicates the most accurate model as estimated by the leave-one-out procedure. Posterior distributions are scaled by their maximum absolute value for comparative purposes. The marginal Bayesian R2 is indicated above each regression plot.

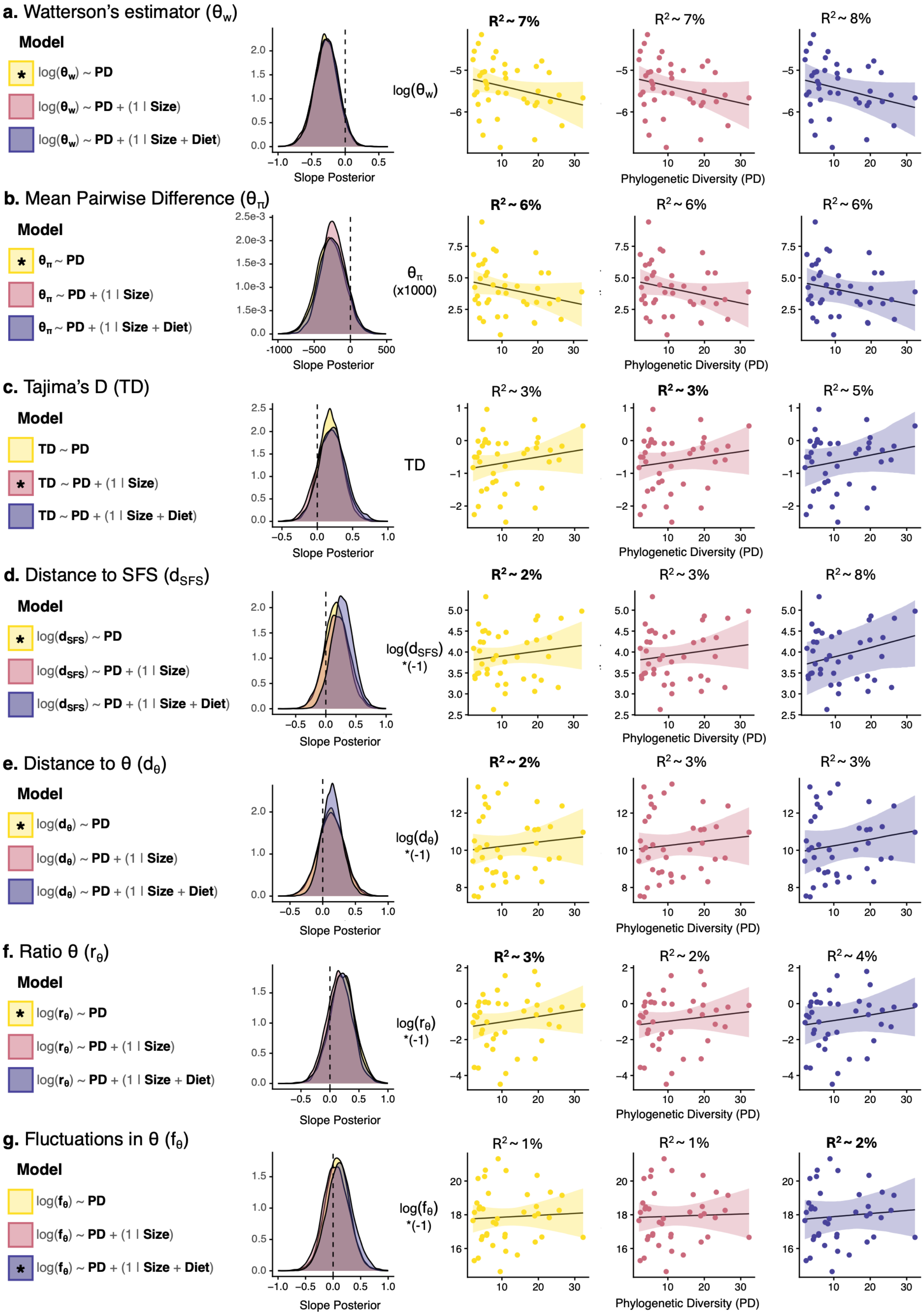

**a.** Watterson's estimator ($\theta_w$)
**Model**
* $\log(\theta_w)$ ~ **PD**
$\log(\theta_w)$ ~ **PD** + (1 | **Size**)
$\log(\theta_w)$ ~ **PD** + (1 | **Size** + **Diet**)
0.0 0.5 1.0 1.5 2.0
−1.0 −0.5 0.0 0.5
Slope Posterior
$\log(\theta_w)$
−5 −6
**$R^2$ ~ 7%**
10 20 30
$R^2$ ~ 7%
−5 −6
10 20 30
$R^2$ ~ 8%
−5 −6
10 20 30
Phylogenetic Diversity (PD)

**b.** Mean Pairwise Difference ($\theta_\pi$)
**Model**
* $\theta_\pi$ ~ **PD**
$\theta_\pi$ ~ **PD** + (1 | **Size**)
$\theta_\pi$ ~ **PD** + (1 | **Size** + **Diet**)
2.5e-3 2.0e-3 1.5e-3 1.0e-3 1.5e-3 0.0
-1000 −500 0 500
Slope Posterior
$\theta_\pi$ (x1000)
**$R^2$ ~ 6%**
7.5 5.0 2.5
10 20 30
$R^2$ ~ 6%
7.5 5.0 2.5
10 20 30
$R^2$ ~ 6%
7.5 5.0 2.5
10 20 30
Phylogenetic Diversity (PD)

**c.** Tajima's D (TD)
**Model**
**TD** ~ **PD**
* **TD** ~ **PD** + (1 | **Size**)
**TD** ~ **PD** + (1 | **Size** + **Diet**)
2.5 2.0 1.5 1.0 0.5 0.0
−0.5 0.0 0.5 1.0
Slope Posterior
TD
$R^2$ ~ 3%
1 0 −1 −2
10 20 30
**$R^2$ ~ 3%**
1 0 −1 −2
10 20 30
$R^2$ ~ 5%
1 0 −1 −2
10 20 30
Phylogenetic Diversity (PD)

**d.** Distance to SFS ($d_{SFS}$)
**Model**
* $\log(d_{SFS})$ ~ **PD**
$\log(d_{SFS})$ ~ **PD** + (1 | **Size**)
$\log(d_{SFS})$ ~ **PD** + (1 | **Size** + **Diet**)
2.0 1.5 1.0 0.5 0.0
−0.5 0.0 0.5 1.0
Slope Posterior
$\log(d_{SFS})$ *(-1)
**$R^2$ ~ 2%**
5.0 4.5 4.0 3.5 3.0 2.5
10 20 30
$R^2$ ~ 3%
5.0 4.5 4.0 3.5 3.0 2.5
10 20 30
$R^2$ ~ 8%
5.0 4.5 4.0 3.5 3.0 2.5
10 20 30
Phylogenetic Diversity (PD)

**e.** Distance to θ ($d_\theta$)
**Model**
* $\log(d_\theta)$ ~ **PD**
$\log(d_\theta)$ ~ **PD** + (1 | **Size**)
$\log(d_\theta)$ ~ **PD** + (1 | **Size** + **Diet**)
2.0 1.0 0.0
−0.5 0.0 0.5 1.0
Slope Posterior
$\log(d_\theta)$ *(-1)
**$R^2$ ~ 2%**
12 10 8
10 20 30
$R^2$ ~ 3%
12 10 8
10 20 30
$R^2$ ~ 3%
12 10 8
10 20 30
Phylogenetic Diversity (PD)

**f.** Ratio θ ($r_\theta$)
**Model**
* $\log(r_\theta)$ ~ **PD**
$\log(r_\theta)$ ~ **PD** + (1 | **Size**)
$\log(r_\theta)$ ~ **PD** + (1 | **Size** + **Diet**)
1.5 1.0 0.5 0.0
−0.5 0.0 0.5 1.0
Slope Posterior
$\log(r_\theta)$ *(-1)
**$R^2$ ~ 3%**
2 0 −2 −4
10 20 30
$R^2$ ~ 2%
2 0 −2 −4
10 20 30
$R^2$ ~ 4%
2 0 −2 −4
10 20 30
Phylogenetic Diversity (PD)

**g.** Fluctuations in θ ($f_\theta$)
**Model**
$\log(f_\theta)$ ~ **PD**
$\log(f_\theta)$ ~ **PD** + (1 | **Size**)
* $\log(f_\theta)$ ~ **PD** + (1 | **Size** + **Diet**)
1.5 1.0 0.5 0.0
−1.0 −0.5 0.0 0.5 1.0
Slope Posterior
$\log(f_\theta)$ *(-1)
$R^2$ ~ 1%
20 18 16
10 20 30
$R^2$ ~ 1%
20 18 16
10 20 30
**$R^2$ ~ 2%**
20 18 16
10 20 30
Phylogenetic Diversity (PD)

**Figure S3. Bayesian Linear models relating genetic indices and phylogenetic diversity (PD) when using 18S marker (n=40).** Each row represents a genetic index, ***a**:* $\theta_w$ estimator based on segregating sites*;* ***b***: $\theta_\pi$ estimator based on the mean pairwise difference; ***c***: Tajima’s D; ***d***: $d_{SFS}$, the distance of the observed *Site Frequency Spectrum* to that expected under a constant population scenario; ***e***: $d_\theta$, the distance of the $\theta$ variation through time inferred by the *stairwayplot* to the $\theta$ estimated under the hypothesis of constant demography; ***f***: $r_\theta$,the ratio of the modern to ancestral $\theta$ inferred by the *stairwayplot*; ***g***: $f_\theta$, the absolute sum of slopes between time intervals of the $\theta$ trajectory inferred by the *stairwayplot*. The four columns represent from left to right: i) the posterior distribution of the slope between genetic index and PD for $mod_{NW}$ (yellow) $mod_{NW-S}$ (red) and $mod_{NW-S-D}$ (purple); and the regression lines between the genetic index and PD under ii) $mod_{NW}$; iii) $mod_{NW-S}$, and iv) $mod_{NW-S-D}$. The asterisk in the legend boxes indicates the most accurate model as estimated by the leave-one-out procedure. Posterior distributions are scaled by their maximum absolute value for comparative purposes. The marginal Bayesian R2 is indicated above each regression plot.

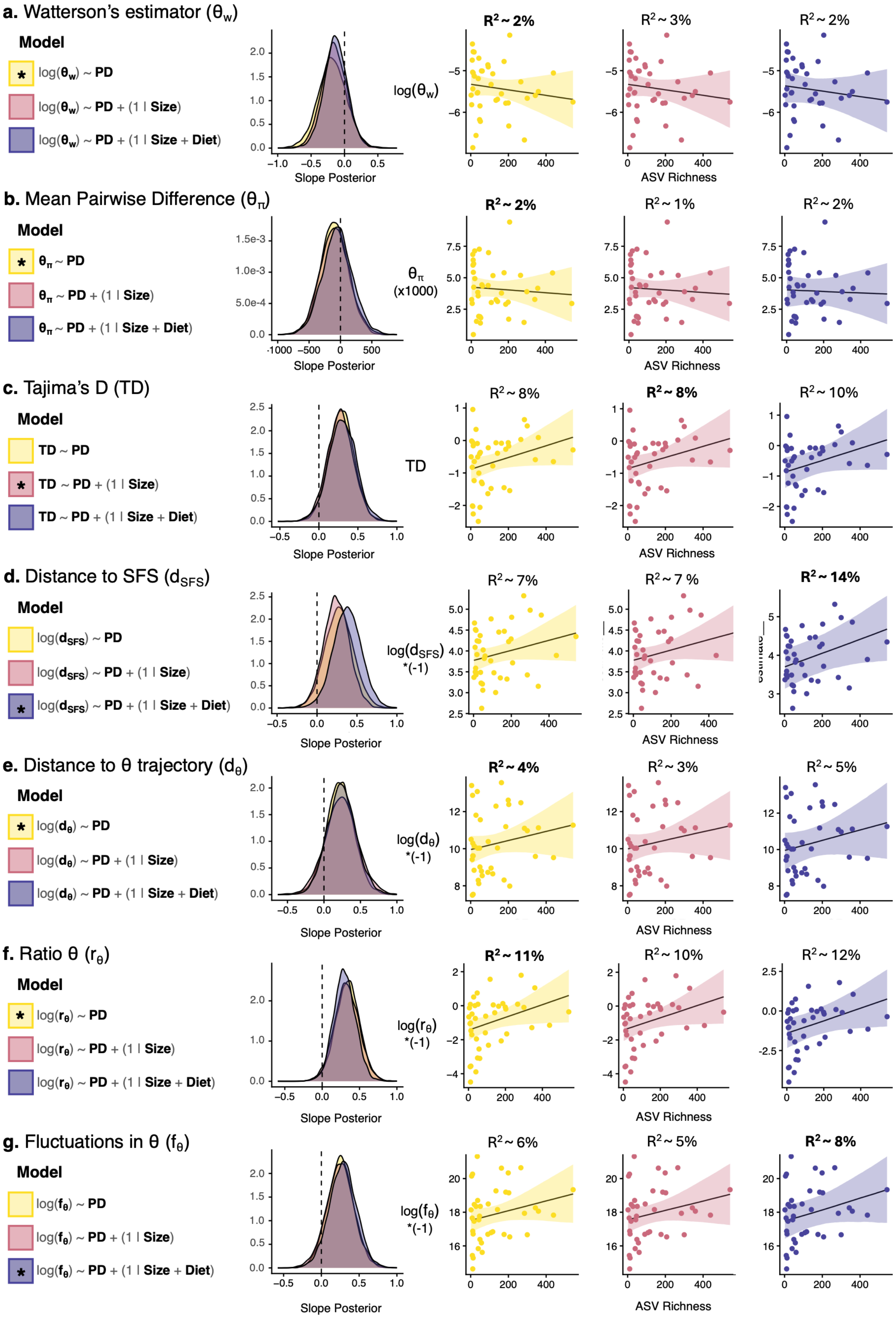

**a.** Watterson's estimator ($\theta_w$)
**Model**
* $\log(\theta_w)$ ~ **PD**
$\log(\theta_w)$ ~ **PD** + (1 | **Size**)
$\log(\theta_w)$ ~ **PD** + (1 | **Size** + **Diet**)
2.0 1.5 1.0 0.5 0.0
−1.0 −0.5 0.0 0.5
Slope Posterior
$\log(\theta_w)$
**$R^2$ ~ 2%**
$R^2$ ~ 3%
$R^2$ ~ 2%
−5 −6
0 200 400
−5 −6
0 200 400
−5 −6
0 200 400
ASV Richness
**b.** Mean Pairwise Difference ($\theta_\pi$)
**Model**
* $\theta_\pi$ ~ **PD**
$\theta_\pi$ ~ **PD** + (1 | **Size**)
$\theta_\pi$ ~ **PD** + (1 | **Size** + **Diet**)
1.5e-3 1.0e-3 5.0e-4 0.0
-1000 −500 0 500
Slope Posterior
$\theta_\pi$ (x1000)
**$R^2$ ~ 2%**
$R^2$ ~ 1%
$R^2$ ~ 2%
7.5 5.0 2.5
0 200 400
7.5 5.0 2.5
0 200 400
7.5 5.0 2.5
0 200 400
ASV Richness
**c.** Tajima's D (TD)
**Model**
**TD** ~ **PD**
* **TD** ~ **PD** + (1 | **Size**)
**TD** ~ **PD** + (1 | **Size** + **Diet**)
2.5 2.0 1.5 1.0 0.5 0.0
−0.5 0.0 0.5 1.0
Slope Posterior
TD
$R^2$ ~ 8%
**$R^2$ ~ 8%**
$R^2$ ~ 10%
1 0 −1 −2
0 200 400
1 0 −1 −2
0 200 400
1 0 −1 −2
0 200 400
ASV Richness
**d.** Distance to SFS ($d_{SFS}$)
**Model**
$\log(d_{SFS})$ ~ **PD**
$\log(d_{SFS})$ ~ **PD** + (1 | **Size**)
* $\log(d_{SFS})$ ~ **PD** + (1 | **Size** + **Diet**)
2.5 2.0 1.5 1.0 0.5 0.0
−0.5 0.0 0.5 1.0
Slope Posterior
$\log(d_{SFS})$ *(-1)
$R^2$ ~ 7%
$R^2$ ~ 7 %
**$R^2$ ~ 14%**
5.0 4.5 4.0 3.5 3.0 2.5
0 200 400
5.0 4.5 4.0 3.5 3.0 2.5
0 200 400
estimate__
5 4 3
0 200 400
ASV Richness
**e.** Distance to θ trajectory ($d_\theta$)
**Model**
* $\log(d_\theta)$ ~ **PD**
$\log(d_\theta)$ ~ **PD** + (1 | **Size**)
$\log(d_\theta)$ ~ **PD** + (1 | **Size** + **Diet**)
2.0 1.5 1.0 0.5 0.0
−0.5 0.0 0.5 1.0
Slope Posterior
$\log(d_\theta)$ *(-1)
**$R^2$ ~ 4%**
$R^2$ ~ 3%
$R^2$ ~ 5%
12 10 8
0 200 400
12 10 8
0 200 400
12 10 8
0 200 400
ASV Richness
**f.** Ratio θ ($r_\theta$)
**Model**
* $\log(r_\theta)$ ~ **PD**
$\log(r_\theta)$ ~ **PD** + (1 | **Size**)
$\log(r_\theta)$ ~ **PD** + (1 | **Size** + **Diet**)
2.0 1.0 0.0
−0.5 0.0 0.5 1.0
Slope Posterior
$\log(r_\theta)$ *(-1)
**$R^2$ ~ 11%**
$R^2$ ~ 10%
$R^2$ ~ 12%
2 0 −2 −4
0 200 400
2 0 −2 −4
0 200 400
2.5 0.0 -2.5
0 200 400
ASV Richness
**g.** Fluctuations in θ ($f_\theta$)
**Model**
$\log(f_\theta)$ ~ **PD**
$\log(f_\theta)$ ~ **PD** + (1 | **Size**)
* $\log(f_\theta)$ ~ **PD** + (1 | **Size** + **Diet**)
2.0 1.5 1.0 0.5 0.0
−0.5 0.0 0.5 1.0
Slope Posterior
$\log(f_\theta)$ *(-1)
$R^2$ ~ 6%
$R^2$ ~ 5%
**$R^2$ ~ 8%**
20 18 16
0 200 400
20 18 16
0 200 400
20 18 16
0 200 400
ASV Richness

**Figure S4. Bayesian Linear models relating genetic indices and ASV richness (R) when using COI marker (n=40).** Each row represents a genetic index, ***a**:* $\theta_w$ estimator based on segregating sites*;* ***b***: $\theta_\pi$ estimator based on the mean pairwise difference; ***c***: Tajima’s D; ***d***: $d_{SFS}$, the distance of the observed *Site Frequency Spectrum* to that expected under a constant population scenario; ***e***: $d_\theta$, the distance of the $\theta$ variation through time inferred by the *stairwayplot* to the $\theta$ estimated under the hypothesis of constant demography; ***f*** : $r_\theta$,the ratio of the modern to ancestral $\theta$ inferred by the *stairwayplot*; ***g***: $f_\theta$, the absolute sum of slopes between time intervals of the $\theta$ trajectory inferred by the *stairwayplot*. The four columns represent from left to right: i) the posterior distribution of the slope between genetic index and PD for $mod_{NW}$ (yellow) $mod_{NW-S}$ (red) and $mod_{NW-S-D}$ (purple); and the regression lines between the genetic index and PD under ii) $mod_{NW}$; iii) $mod_{NW-S}$, and iv) $mod_{NW-S-D}$. The asterisk in the legend boxes indicates the most accurate model as estimated by the leave-one-out procedure. Posterior distributions are scaled by their maximum absolute value for comparative purposes. The marginal Bayesian R2 is indicated above each regression plot.

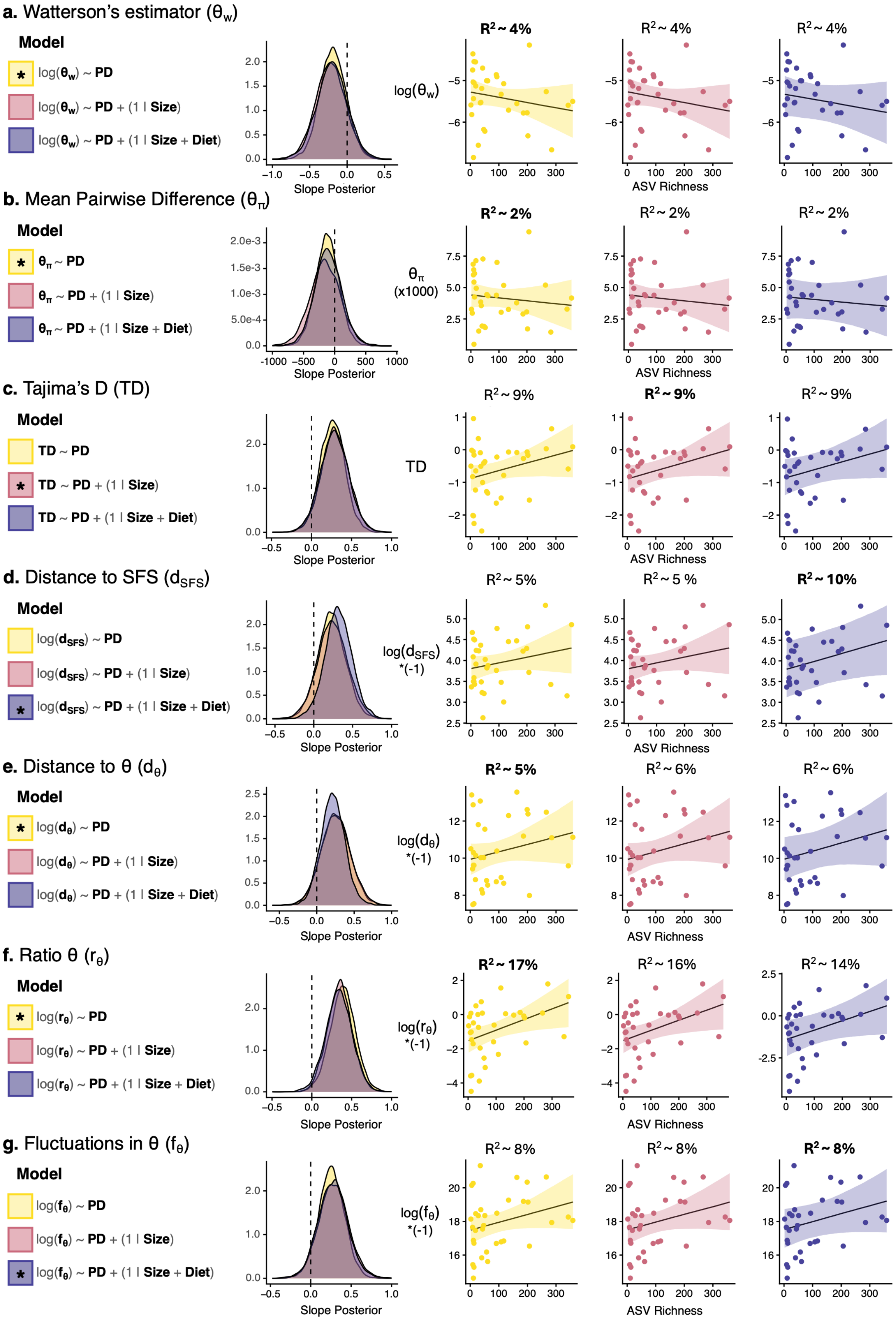

**a.** Watterson's estimator ($\theta_w$)
**Model**
* log($\theta_w$) ~ **PD**
log($\theta_w$) ~ **PD** + (1 | **Size**)
log($\theta_w$) ~ **PD** + (1 | **Size** + **Diet**)
0.0 0.5 1.0 1.5 2.0
−1.0 −0.5 0.0 0.5
Slope Posterior
log($\theta_w$)
**$R^2$ ~ 4%**
$R^2$ ~ 4%
$R^2$ ~ 4%
−5 −6
0 100 200 300
ASV Richness

**b.** Mean Pairwise Difference ($\theta_\pi$)
**Model**
* $\theta_\pi$ ~ **PD**
$\theta_\pi$ ~ **PD** + (1 | **Size**)
$\theta_\pi$ ~ **PD** + (1 | **Size** + **Diet**)
0.0 5.0e-4 1.0e-3 1.5e-3 2.0e-3
-1000 −500 0 500 1000
Slope Posterior
$\theta_\pi$ (x1000)
**$R^2$ ~ 2%**
$R^2$ ~ 2%
$R^2$ ~ 2%
7.5 5.0 2.5
0 100 200 300
ASV Richness

**c.** Tajima's D (TD)
**Model**
**TD** ~ **PD**
* **TD** ~ **PD** + (1 | **Size**)
**TD** ~ **PD** + (1 | **Size** + **Diet**)
0.0 1.0 2.0
−0.5 0.0 0.5 1.0
Slope Posterior
TD
$R^2$ ~ 9%
**$R^2$ ~ 9%**
$R^2$ ~ 9%
1 0 −1 −2
0 100 200 300
ASV Richness

**d.** Distance to SFS ($d_{SFS}$)
**Model**
log($d_{SFS}$) ~ **PD**
log($d_{SFS}$) ~ **PD** + (1 | **Size**)
* log($d_{SFS}$) ~ **PD** + (1 | **Size** + **Diet**)
0.0 0.5 1.0 1.5 2.0
−0.5 0.0 0.5 1.0
Slope Posterior
log($d_{SFS}$) *(-1)
$R^2$ ~ 5%
$R^2$ ~ 5 %
**$R^2$ ~ 10%**
5.0 4.5 4.0 3.5 3.0 2.5
0 100 200 300
ASV Richness

**e.** Distance to θ ($d_\theta$)
**Model**
* log($d_\theta$) ~ **PD**
log($d_\theta$) ~ **PD** + (1 | **Size**)
log($d_\theta$) ~ **PD** + (1 | **Size** + **Diet**)
0.0 0.5 1.0 1.5 2.0 2.5
−0.5 0.0 0.5 1.0
Slope Posterior
log($d_\theta$) *(-1)
**$R^2$ ~ 5%**
$R^2$ ~ 6%
$R^2$ ~ 6%
12 10 8
0 100 200 300
ASV Richness

**f.** Ratio θ ($r_\theta$)
**Model**
* log($r_\theta$) ~ **PD**
log($r_\theta$) ~ **PD** + (1 | **Size**)
log($r_\theta$) ~ **PD** + (1 | **Size** + **Diet**)
0.0 1.0 2.0
−0.5 0.0 0.5 1.0
Slope Posterior
log($r_\theta$) *(-1)
**$R^2$ ~ 17%**
$R^2$ ~ 16%
$R^2$ ~ 14%
2 0 −2 −4
2.5 0.0 -2.5
0 100 200 300
ASV Richness

**g.** Fluctuations in θ ($f_\theta$)
**Model**
log($f_\theta$) ~ **PD**
log($f_\theta$) ~ **PD** + (1 | **Size**)
* log($f_\theta$) ~ **PD** + (1 | **Size** + **Diet**)
0.0 1.0 2.0
−0.5 0.0 0.5 1.0
Slope Posterior
log($f_\theta$) *(-1)
$R^2$ ~ 8%
$R^2$ ~ 8%
**$R^2$ ~ 8%**
20 18 16
0 100 200 300
ASV Richness

**Figure S5. Bayesian Linear models relating genetic indices and ASV richness (R) when using COI marker subset for herbivorous species (n=34).** Each row represents a genetic index, ***a**:* $\theta_w$ estimator based on segregating sites*;* ***b***: $\theta_\pi$ estimator based on the mean pairwise difference; ***c***: Tajima’s D; ***d***: $d_{SFS}$, the distance of the observed *Site Frequency Spectrum* to that expected under a constant population scenario; ***e***: $d_\theta$, the distance of the $\theta$ variation through time inferred by the *stairwayplot* to the $\theta$ estimated under the hypothesis of constant demography; ***f*** : $r_\theta$,the ratio of the modern to ancestral $\theta$ inferred by the *stairwayplot*; ***g***: $f_\theta$, the absolute sum of slopes between time intervals of the $\theta$ trajectory inferred by the *stairwayplot*. The four columns represent from left to right: i) the posterior distribution of the slope between genetic index and PD for $mod_{NW}$ (yellow) $mod_{NW-S}$ (red) and $mod_{NW-S-D}$ (purple); and the regression lines between the genetic index and PD under ii) $mod_{NW}$; iii) $mod_{NW-S}$, and iv) $mod_{NW-S-D}$. The asterisk in the legend boxes indicates the most accurate model as estimated by the leave-one-out procedure. Posterior distributions are scaled by their maximum absolute value for comparative purposes. The marginal Bayesian R2 is indicated above each regression plot.

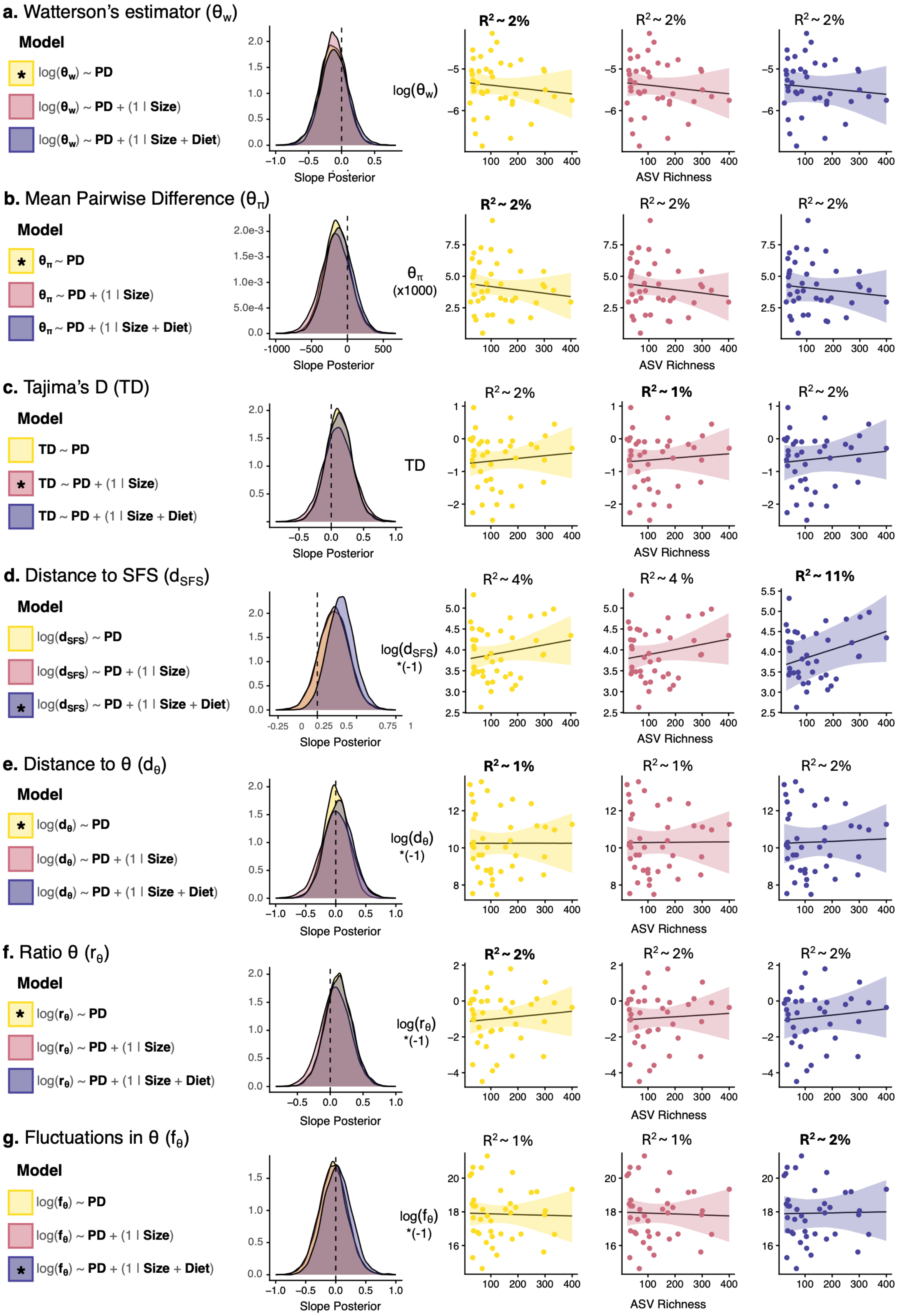

**a.** Watterson's estimator ($\theta_w$)
**Model**
* log($\theta_w$) ~ **PD**
log($\theta_w$) ~ **PD** + (1 | **Size**)
log($\theta_w$) ~ **PD** + (1 | **Size** + **Diet**)
2.0 1.5 1.0 0.5 0.0
−1.0 −0.5 0.0 0.5
Slope Posterior
log($\theta_w$)
−5 −6
**$R^2$ ~ 2%**
100 200 300 400
$R^2$ ~ 2%
−5 −6
100 200 300 400
$R^2$ ~ 2%
−5 −6
100 200 300 400
ASV Richness

**b.** Mean Pairwise Difference ($\theta_\pi$)
**Model**
* $\theta_\pi$ ~ **PD**
$\theta_\pi$ ~ **PD** + (1 | **Size**)
$\theta_\pi$ ~ **PD** + (1 | **Size** + **Diet**)
2.0e-3 1.5e-3 1.0e-3 5.0e-4 0.0
-1000 −500 0 500
Slope Posterior
$\theta_\pi$ (x1000)
**$R^2$ ~ 2%**
7.5 5.0 2.5
100 200 300 400
$R^2$ ~ 2%
7.5 5.0 2.5
100 200 300 400
$R^2$ ~ 2%
7.5 5.0 2.5
100 200 300 400
ASV Richness

**c.** Tajima's D (TD)
**Model**
**TD** ~ **PD**
* **TD** ~ **PD** + (1 | **Size**)
**TD** ~ **PD** + (1 | **Size** + **Diet**)
2.0 1.5 1.0 0.5
−0.5 0.0 0.5 1.0
Slope Posterior
TD
$R^2$ ~ 2%
1 0 −1 −2
100 200 300 400
**$R^2$ ~ 1%**
1 0 −1 −2
100 200 300 400
$R^2$ ~ 2%
1 0 −1 −2
100 200 300 400
ASV Richness

**d.** Distance to SFS ($d_{SFS}$)
**Model**
log($d_{SFS}$) ~ **PD**
log($d_{SFS}$) ~ **PD** + (1 | **Size**)
* log($d_{SFS}$) ~ **PD** + (1 | **Size** + **Diet**)
2.0 1.5 1.0 0.5 0.0
-0.25 0 0.25 0.5 0.75 1
Slope Posterior
log($d_{SFS}$) *(-1)
$R^2$ ~ 4%
5.0 4.5 4.0 3.5 3.0 2.5
100 200 300 400
$R^2$ ~ 4 %
5.0 4.5 4.0 3.5 3.0 2.5
100 200 300 400
**$R^2$ ~ 11%**
5.5 5.0 4.5 4.0 3.5 3.0 2.5
100 200 300 400
ASV Richness

**e.** Distance to θ ($d_\theta$)
**Model**
* log($d_\theta$) ~ **PD**
log($d_\theta$) ~ **PD** + (1 | **Size**)
log($d_\theta$) ~ **PD** + (1 | **Size** + **Diet**)
2.0 1.5 1.0 0.5 0.0
−1.0 −0.5 0.0 0.5 1.0
Slope Posterior
log($d_\theta$) *(-1)
**$R^2$ ~ 1%**
12 10 8
100 200 300 400
$R^2$ ~ 1%
12 10 8
100 200 300 400
$R^2$ ~ 2%
12 10 8
100 200 300 400
ASV Richness

**f.** Ratio θ ($r_\theta$)
**Model**
* log($r_\theta$) ~ **PD**
log($r_\theta$) ~ **PD** + (1 | **Size**)
log($r_\theta$) ~ **PD** + (1 | **Size** + **Diet**)
2.0 1.5 1.0 0.5 0.0
−0.5 0.0 0.5 1.0
Slope Posterior
log($r_\theta$) *(-1)
**$R^2$ ~ 2%**
2 0 −2 −4
100 200 300 400
$R^2$ ~ 2%
2 0 −2 −4
100 200 300 400
$R^2$ ~ 2%
2 0 −2 −4
100 200 300 400
ASV Richness

**g.** Fluctuations in θ ($f_\theta$)
**Model**
log($f_\theta$) ~ **PD**
log($f_\theta$) ~ **PD** + (1 | **Size**)
* log($f_\theta$) ~ **PD** + (1 | **Size** + **Diet**)
1.5 1.0 0.5 0.0
−1.0 −0.5 0.0 0.5 1.0
Slope Posterior
log($f_\theta$) *(-1)
$R^2$ ~ 1%
20 18 16
100 200 300 400
$R^2$ ~ 1%
20 18 16
100 200 300 400
**$R^2$ ~ 2%**
20 18 16
100 200 300 400
ASV Richness

**Figure S6. Bayesian Linear models relating genetic indices and ASV richness (R) when using 18S marker (n=40).** Each row represents a genetic index, ***a**:* $\theta_w$ estimator based on segregating sites*;* ***b***: $\theta_\pi$ estimator based on the mean pairwise difference; ***c***: Tajima’s D; ***d***: $d_{SFS}$, the distance of the observed *Site Frequency Spectrum* to that expected under a constant population scenario; ***e***: $d_\theta$, the distance of the $\theta$ variation through time inferred by the *stairwayplot* to the $\theta$ estimated under the hypothesis of constant demography; ***f***: $r_\theta$,the ratio of the modern to ancestral $\theta$ inferred by the *stairwayplot*; ***g***: $f_\theta$, the absolute sum of slopes between time intervals of the $\theta$ trajectory inferred by the *stairwayplot*. The four columns represent from left to right: i) the posterior distribution of the slope between genetic index and PD for $mod_{NW}$ (yellow) $mod_{NW-S}$ (red) and $mod_{NW-S-D}$ (purple); and the regression lines between the genetic index and PD under ii) $mod_{NW}$; iii) $mod_{NW-S}$, and iv) $mod_{NW-S-D}$. The asterisk in the legend boxes indicates the most accurate model as estimated by the leave-one-out procedure. Posterior distributions are scaled by their maximum absolute value for comparative purposes. The marginal Bayesian R2 is indicated above each regression plot.

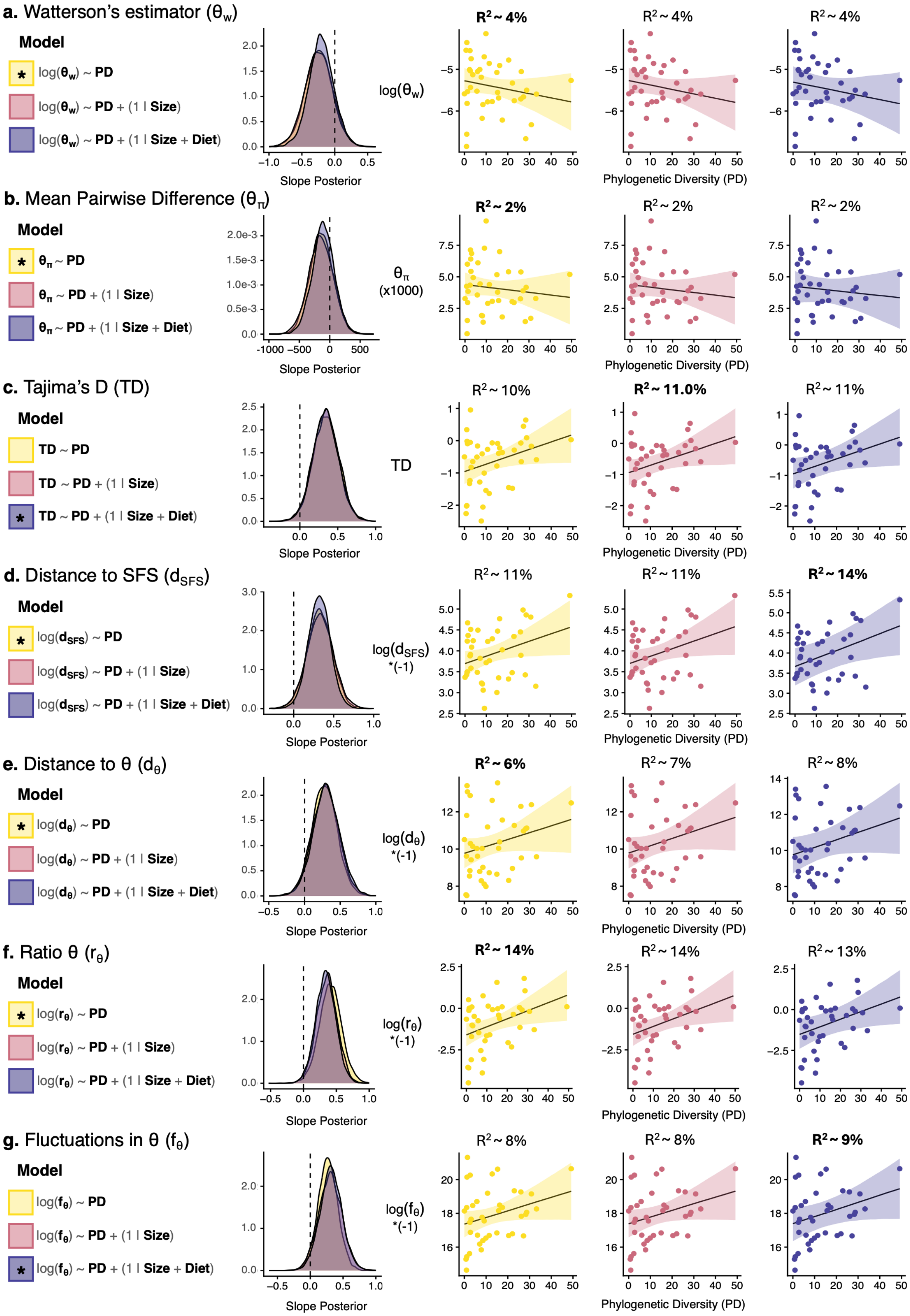

**a.** Watterson's estimator ($\theta_w$)
**Model**
* $\log(\theta_w)$ ~ **PD**
$\log(\theta_w)$ ~ **PD** + (1 | **Size**)
$\log(\theta_w)$ ~ **PD** + (1 | **Size** + **Diet**)
0.0 0.5 1.0 1.5 2.0
−1.0 −0.5 0.0 0.5
Slope Posterior
$\log(\theta_w)$
**$R^2$ ~ 4%**
$R^2$ ~ 4%
$R^2$ ~ 4%
−5 −6
0 10 20 30 40 50
−5 −6
0 10 20 30 40 50
−5 −6
0 10 20 30 40 50
Phylogenetic Diversity (PD)

**b.** Mean Pairwise Difference ($\theta_\pi$)
**Model**
* $\theta_\pi$ ~ **PD**
$\theta_\pi$ ~ **PD** + (1 | **Size**)
$\theta_\pi$ ~ **PD** + (1 | **Size** + **Diet**)
0.0 0.5e-3 1.0e-3 1.5e-3 2.0e-3
-1000 −500 0 500
Slope Posterior
$\theta_\pi$ (x1000)
**$R^2$ ~ 2%**
$R^2$ ~ 2%
$R^2$ ~ 2%
2.5 5.0 7.5
0 10 20 30 40 50
2.5 5.0 7.5
0 10 20 30 40 50
2.5 5.0 7.5
0 10 20 30 40 50
Phylogenetic Diversity (PD)

**c.** Tajima's D (TD)
**Model**
**TD** ~ **PD**
**TD** ~ **PD** + (1 | **Size**)
* **TD** ~ **PD** + (1 | **Size** + **Diet**)
0.0 0.5 1.0 1.5 2.0 2.5
0.0 0.5 1.0
Slope Posterior
TD
$R^2$ ~ 10%
**$R^2$ ~ 11.0%**
$R^2$ ~ 11%
1 0 −1 −2
0 10 20 30 40 50
1 0 −1 −2
0 10 20 30 40 50
1 0 −1 −2
0 10 20 30 40 50
Phylogenetic Diversity (PD)

**d.** Distance to SFS ($d_{SFS}$)
**Model**
* $\log(d_{SFS})$ ~ **PD**
$\log(d_{SFS})$ ~ **PD** + (1 | **Size**)
$\log(d_{SFS})$ ~ **PD** + (1 | **Size** + **Diet**)
0.0 1.0 2.0 3.0
0.0 0.5 1.0
Slope Posterior
$\log(d_{SFS})$ *(-1)
$R^2$ ~ 11%
$R^2$ ~ 11%
**$R^2$ ~ 14%**
2.5 3.0 3.5 4.0 4.5 5.0
0 10 20 30 40 50
2.5 3.0 3.5 4.0 4.5 5.0
0 10 20 30 40 50
2.5 3.0 3.5 4.0 4.5 5.0 5.5
0 10 20 30 40 50
Phylogenetic Diversity (PD)

**e.** Distance to θ ($d_\theta$)
**Model**
* $\log(d_\theta)$ ~ **PD**
$\log(d_\theta)$ ~ **PD** + (1 | **Size**)
$\log(d_\theta)$ ~ **PD** + (1 | **Size** + **Diet**)
0.0 0.5 1.0 1.5 2.0
−0.5 0.0 0.5 1.0
Slope Posterior
$\log(d_\theta)$ *(-1)
**$R^2$ ~ 6%**
$R^2$ ~ 7%
$R^2$ ~ 8%
8 10 12
0 10 20 30 40 50
8 10 12
0 10 20 30 40 50
8 10 12 14
0 10 20 30 40 50
Phylogenetic Diversity (PD)

**f.** Ratio θ ($r_\theta$)
**Model**
* $\log(r_\theta)$ ~ **PD**
$\log(r_\theta)$ ~ **PD** + (1 | **Size**)
$\log(r_\theta)$ ~ **PD** + (1 | **Size** + **Diet**)
0.0 1.0 2.0
−0.5 0.0 0.5 1.0
Slope Posterior
$\log(r_\theta)$ *(-1)
**$R^2$ ~ 14%**
$R^2$ ~ 14%
$R^2$ ~ 13%
2.5 0.0 −2.5
0 10 20 30 40 50
2.5 0.0 −2.5
0 10 20 30 40 50
2.5 0.0 −2.5
0 10 20 30 40 50
Phylogenetic Diversity (PD)

**g.** Fluctuations in θ ($f_\theta$)
**Model**
$\log(f_\theta)$ ~ **PD**
$\log(f_\theta)$ ~ **PD** + (1 | **Size**)
* $\log(f_\theta)$ ~ **PD** + (1 | **Size** + **Diet**)
0.0 1.0 2.0
−0.5 0.0 0.5 1.0
Slope Posterior
$\log(f_\theta)$ *(-1)
$R^2$ ~ 8%
$R^2$ ~ 8%
**$R^2$ ~ 9%**
16 18 20
0 10 20 30 40 50
16 18 20
0 10 20 30 40 50
16 18 20
0 10 20 30 40 50
Phylogenetic Diversity (PD)

**Figure S7. Bayesian Linear models relating genetic indices and phylogenetic diversity (PD) when using COI marker (n=40) when computing PD on a subset of 7 individuals.** Each row represents a genetic index, ***a***: $\theta_w$ estimator based on segregating sites; ***b***: $\theta_\pi$ estimator based on the mean pairwise difference; ***c***: Tajima’s D; ***d***: $d_{SFS}$, the distance of the observed *Site Frequency Spectrum* to that expected under a constant population scenario; ***e***: $d_\theta$, the distance of the $\theta$ variation through time inferred by the *stairwayplot* to the $\theta$ estimated under the hypothesis of constant demography; ***f***: $r_\theta$,the ratio of the modern to ancestral $\theta$ inferred by the *stairwayplot*; ***g***: $f_\theta$, the absolute sum of slopes between time intervals of the $\theta$ trajectory inferred by the *stairwayplot*. The four columns represent from left to right: i) the posterior distribution of the slope between genetic index and PD for $mod_{NW}$ (yellow) $mod_{NW-S}$ (red) and $mod_{NW-S-D}$ (purple); and the regression lines between the genetic index and PD under ii) $mod_{NW}$; iii) $mod_{NW-S}$, and iv) $mod_{NW-S-D}$. The asterisk in the legend boxes indicates the most accurate model as estimated by the leave-one-out procedure. Posterior distributions are scaled by their maximum absolute value for comparative purposes. The marginal Bayesian R2 is indicated above each regression plot.
