## Supplementary figures and images for "The demographic cost of dietary specialization"

### Figure S1

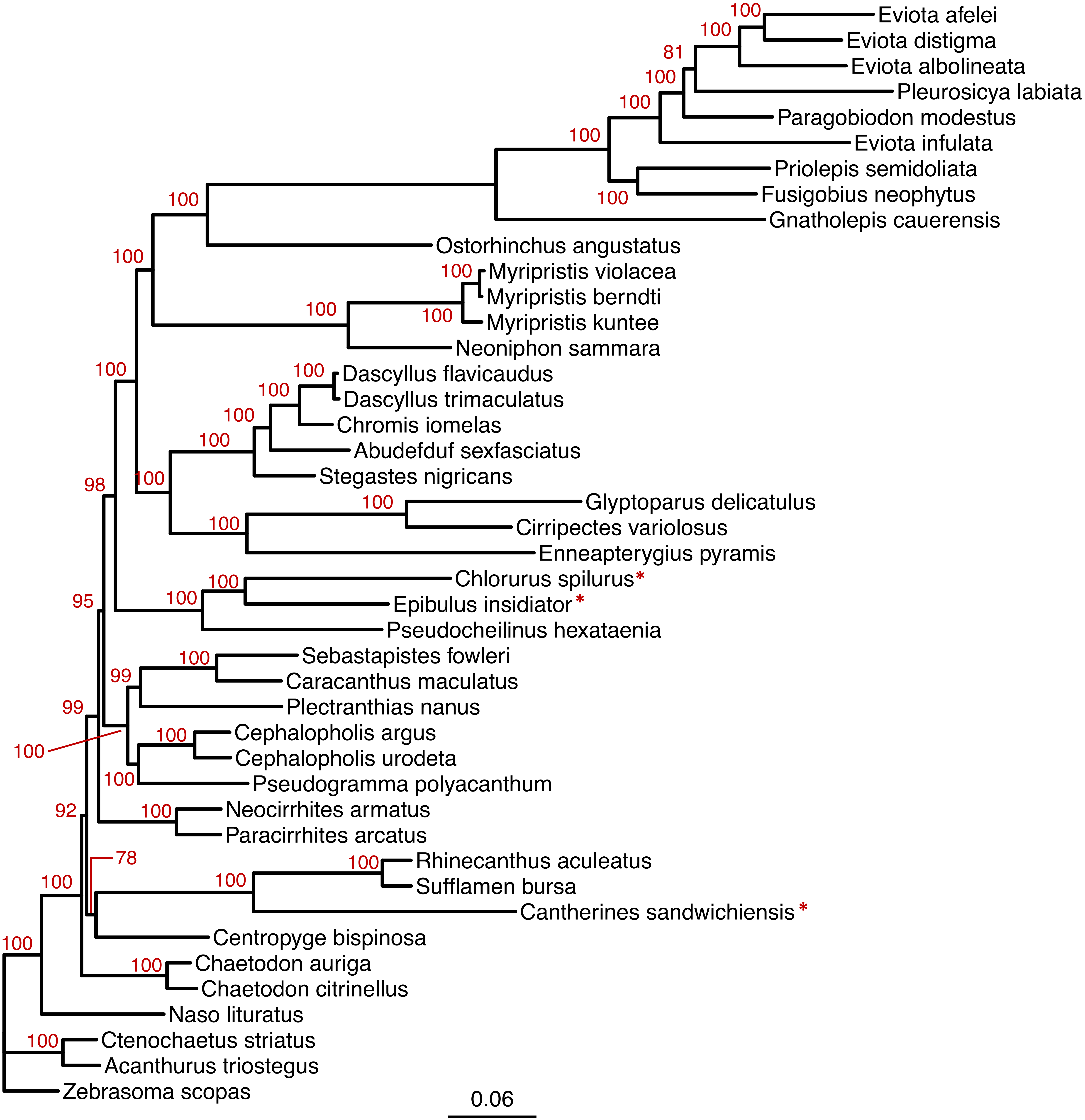

100
Eviota afelei
100
Eviota distigma
81
Eviota albolineata
100
Pleurosicya labiata
100
Paragobiodon modestus
100
Eviota infulata
Priolepis semidoliata
100
Fusigobius neophytus
100
Gnatholepis cauerensis
Ostorhinchus angustatus
100
100
Myripristis violacea
Myripristis berndti
100
100
Myripristis kuntee
Neoniphon sammara
100
100
Dascyllus flavicaudus
100
Dascyllus trimaculatus
100
Chromis iomelas
100
Abudefduf sexfasciatus
100
Stegastes nigricans
98
100
Glyptoparus delicatulus
100
Cirripectes variolosus
Enneapterygius pyramis
100
Chlorurus spilurus*
95
100
Epibulus insidiator*
Pseudocheilinus hexataenia
100
Sebastapistes fowleri
99
Caracanthus maculatus
99
Plectranthias nanus
100
Cephalopholis argus
100
Cephalopholis urodeta
100
Pseudogramma polyacanthum
92
100
Neocirrhites armatus
Paracirrhites arcatus
78
100
Rhinecanthus aculeatus
100
100
Sufflamen bursa
Cantherines sandwichiensis*
Centropyge bispinosa
100
100
Chaetodon auriga
Chaetodon citrinellus
Naso lituratus
100
Ctenochaetus striatus
Acanthurus triostegus
Zebrasoma scopas
0.06

### Figure S2

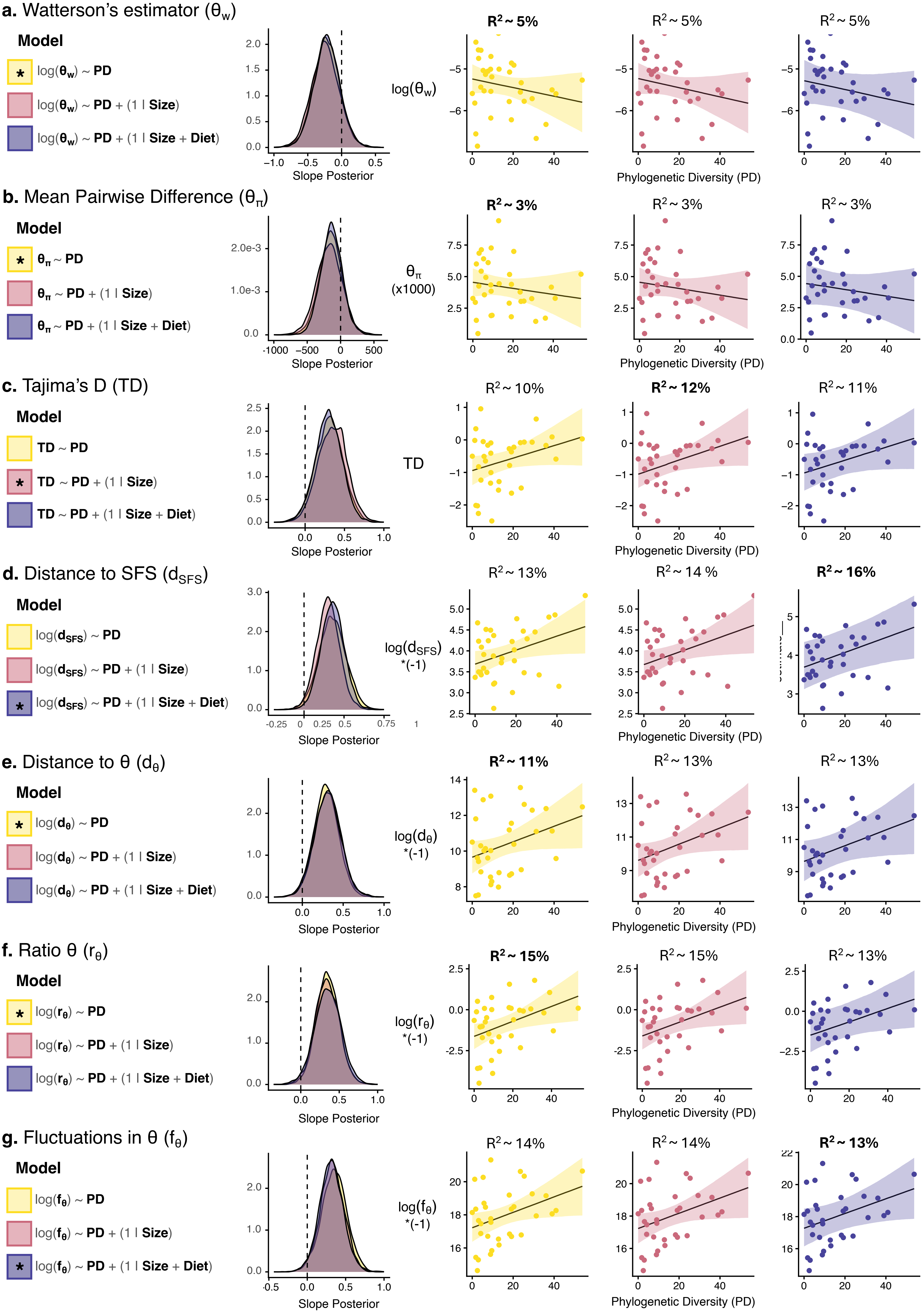

a. Watterson's estimator ($\theta_w$)
Model
* log($\theta_w$) ~ PD
log($\theta_w$) ~ PD + (1 | Size)
log($\theta_w$) ~ PD + (1 | Size + Diet)
0.0 0.5 1.0 1.5 2.0
−1.0 −0.5 0.0 0.5
Slope Posterior
log($\theta_w$)
$R^2$ ~ 5%
−5 −6
0 20 40
$R^2$ ~ 5%
−5 −6
0 20 40
$R^2$ ~ 5%
−5 −6
0 20 40
Phylogenetic Diversity (PD)
b. Mean Pairwise Difference ($\theta_\pi$)
Model
* $\theta_\pi$ ~ PD
$\theta_\pi$ ~ PD + (1 | Size)
$\theta_\pi$ ~ PD + (1 | Size + Diet)
0.0 1.0e-3 2.0e-3
-1000 −500 0 500
Slope Posterior
$\theta_\pi$ (x1000)
$R^2$ ~ 3%
2.5 5.0 7.5
0 20 40
$R^2$ ~ 3%
2.5 5.0 7.5
0 20 40
$R^2$ ~ 3%
0.0 2.5 5.0 7.5
0 20 40
Phylogenetic Diversity (PD)
c. Tajima's D (TD)
Model
TD ~ PD
* TD ~ PD + (1 | Size)
TD ~ PD + (1 | Size + Diet)
0.0 0.5 1.0 1.5 2.0 2.5
0.0 0.5 1.0
Slope Posterior
TD
$R^2$ ~ 10%
−2 −1 0 1
0 20 40
$R^2$ ~ 12%
−2 −1 0 1
0 20 40
$R^2$ ~ 11%
−2 −1 0 1
0 20 40
Phylogenetic Diversity (PD)
d. Distance to SFS ($d_{SFS}$)
Model
log($d_{SFS}$) ~ PD
log($d_{SFS}$) ~ PD + (1 | Size)
* log($d_{SFS}$) ~ PD + (1 | Size + Diet)
0.0 1.0 2.0 3.0
-0.25 0 0.25 0.5 0.75 1
Slope Posterior
log($d_{SFS}$) *(-1)
$R^2$ ~ 13%
2.5 3.0 3.5 4.0 4.5 5.0
0 20 40
$R^2$ ~ 14 %
2.5 3.0 3.5 4.0 4.5 5.0
0 20 40
$R^2$ ~ 16%
3 4 5
0 20 40
Phylogenetic Diversity (PD)
e. Distance to θ ($d_\theta$)
Model
* log($d_\theta$) ~ PD
log($d_\theta$) ~ PD + (1 | Size)
log($d_\theta$) ~ PD + (1 | Size + Diet)
0.0 1.0 2.0
0.0 0.5 1.0
Slope Posterior
log($d_\theta$) *(-1)
$R^2$ ~ 11%
8 10 12 14
0 20 40
$R^2$ ~ 13%
9 11 13
0 20 40
$R^2$ ~ 13%
9 11 13
0 20 40
Phylogenetic Diversity (PD)
f. Ratio θ ($r_\theta$)
Model
* log($r_\theta$) ~ PD
log($r_\theta$) ~ PD + (1 | Size)
log($r_\theta$) ~ PD + (1 | Size + Diet)
0.0 1.0 2.0
0.0 0.5 1.0
Slope Posterior
log($r_\theta$) *(-1)
$R^2$ ~ 15%
-2.5 0.0 2.5
0 20 40
$R^2$ ~ 15%
-2.5 0.0 2.5
0 20 40
$R^2$ ~ 13%
−2.5 0.0 2.5
0 20 40
Phylogenetic Diversity (PD)
g. Fluctuations in θ ($f_\theta$)
Model
log($f_\theta$) ~ PD
log($f_\theta$) ~ PD + (1 | Size)
* log($f_\theta$) ~ PD + (1 | Size + Diet)
0.0 1.0 2.0
-0.5 0.0 0.5 1.0
Slope Posterior
log($f_\theta$) *(-1)
$R^2$ ~ 14%
16 18 20
0 20 40
$R^2$ ~ 14%
16 18 20
0 20 40
$R^2$ ~ 13%
16 18 20 22
0 20 40
Phylogenetic Diversity (PD)

### Figure S3

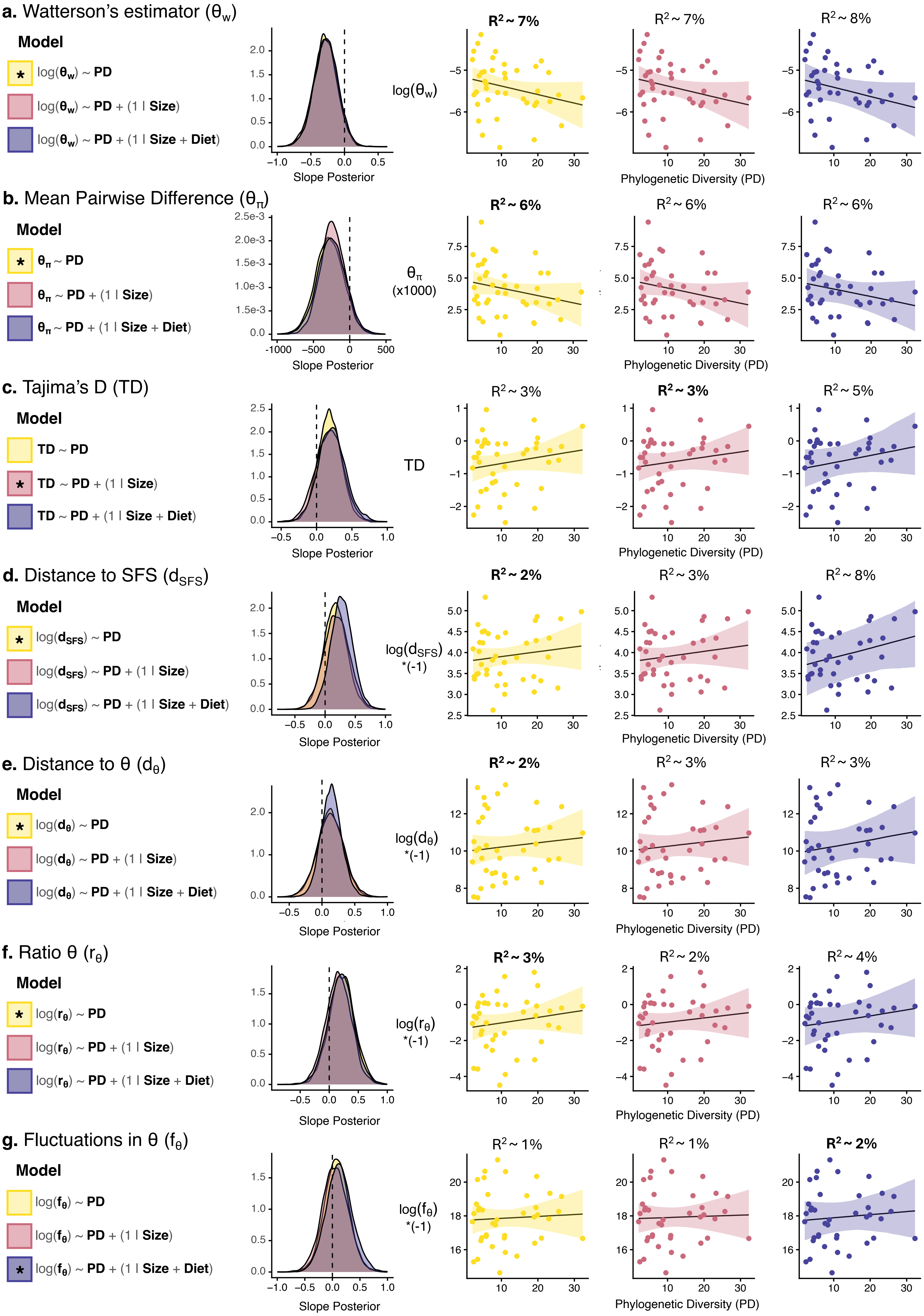

**a.** Watterson’s estimator ($\theta_w$)
**Model**
* log($\theta_w$) ~ **PD**
log($\theta_w$) ~ **PD** + (1 | **Size**)
log($\theta_w$) ~ **PD** + (1 | **Size** + **Diet**)
2.0 1.5 1.0 0.5 0.0
−1.0 −0.5 0.0 0.5
Slope Posterior
log($\theta_w$)
**$R^2$ ~ 7%**
$R^2$ ~ 7%
$R^2$ ~ 8%
−5 −6
10 20 30
−5 −6
10 20 30
−5 −6
10 20 30
Phylogenetic Diversity (PD)
**b.** Mean Pairwise Difference ($\theta_\pi$)
**Model**
* $\theta_\pi$ ~ **PD**
$\theta_\pi$ ~ **PD** + (1 | **Size**)
$\theta_\pi$ ~ **PD** + (1 | **Size** + **Diet**)
2.5e-3 2.0e-3 1.5e-3 1.0e-3 1.5e-3 0.0
-1000 −500 0 500
Slope Posterior
$\theta_\pi$ (x1000)
**$R^2$ ~ 6%**
$R^2$ ~ 6%
$R^2$ ~ 6%
7.5 5.0 2.5
10 20 30
7.5 5.0 2.5
10 20 30
7.5 5.0 2.5
10 20 30
Phylogenetic Diversity (PD)
**c.** Tajima’s D (TD)
**Model**
**TD** ~ **PD**
* **TD** ~ **PD** + (1 | **Size**)
**TD** ~ **PD** + (1 | **Size** + **Diet**)
2.5 2.0 1.5 1.0 0.5 0.0
−0.5 0.0 0.5 1.0
Slope Posterior
TD
$R^2$ ~ 3%
**$R^2$ ~ 3%**
$R^2$ ~ 5%
1 0 −1 −2
10 20 30
1 0 −1 −2
10 20 30
1 0 −1 −2
10 20 30
Phylogenetic Diversity (PD)
**d.** Distance to SFS ($d_{SFS}$)
**Model**
* log($d_{SFS}$) ~ **PD**
log($d_{SFS}$) ~ **PD** + (1 | **Size**)
log($d_{SFS}$) ~ **PD** + (1 | **Size** + **Diet**)
2.0 1.5 1.0 0.5 0.0
−0.5 0.0 0.5 1.0
Slope Posterior
log($d_{SFS}$) *(-1)
**$R^2$ ~ 2%**
$R^2$ ~ 3%
$R^2$ ~ 8%
5.0 4.5 4.0 3.5 3.0 2.5
10 20 30
5.0 4.5 4.0 3.5 3.0 2.5
10 20 30
5.0 4.5 4.0 3.5 3.0 2.5
10 20 30
Phylogenetic Diversity (PD)
**e.** Distance to θ ($d_\theta$)
**Model**
* log($d_\theta$) ~ **PD**
log($d_\theta$) ~ **PD** + (1 | **Size**)
log($d_\theta$) ~ **PD** + (1 | **Size** + **Diet**)
2.0 1.0 0.0
−0.5 0.0 0.5 1.0
Slope Posterior
log($d_\theta$) *(-1)
**$R^2$ ~ 2%**
$R^2$ ~ 3%
$R^2$ ~ 3%
12 10 8
10 20 30
12 10 8
10 20 30
12 10 8
10 20 30
Phylogenetic Diversity (PD)
**f.** Ratio θ ($r_\theta$)
**Model**
* log($r_\theta$) ~ **PD**
log($r_\theta$) ~ **PD** + (1 | **Size**)
log($r_\theta$) ~ **PD** + (1 | **Size** + **Diet**)
1.5 1.0 0.5 0.0
−0.5 0.0 0.5 1.0
Slope Posterior
log($r_\theta$) *(-1)
**$R^2$ ~ 3%**
$R^2$ ~ 2%
$R^2$ ~ 4%
2 0 −2 −4
10 20 30
2 0 −2 −4
10 20 30
2 0 −2 −4
10 20 30
Phylogenetic Diversity (PD)
**g.** Fluctuations in θ ($f_\theta$)
**Model**
log($f_\theta$) ~ **PD**
log($f_\theta$) ~ **PD** + (1 | **Size**)
* log($f_\theta$) ~ **PD** + (1 | **Size** + **Diet**)
1.5 1.0 0.5 0.0
−1.0 −0.5 0.0 0.5 1.0
Slope Posterior
log($f_\theta$) *(-1)
$R^2$ ~ 1%
$R^2$ ~ 1%
**$R^2$ ~ 2%**
20 18 16
10 20 30
20 18 16
10 20 30
20 18 16
10 20 30
Phylogenetic Diversity (PD)

### Figure S4

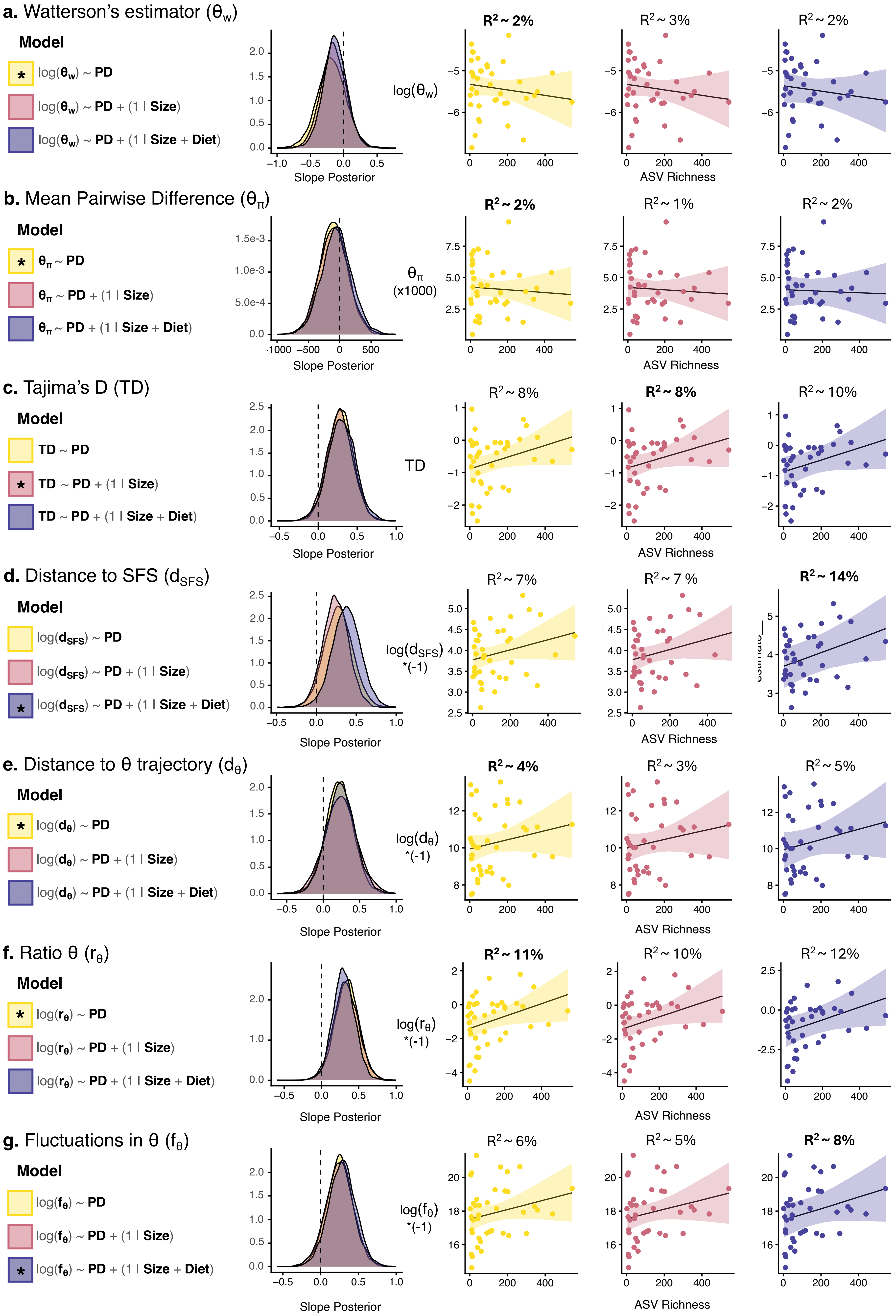


a. Watterson’s estimator ($θ_w$)
Model
* log($θ_w$) ~ PD
log($θ_w$) ~ PD + (1 | Size)
log($θ_w$) ~ PD + (1 | Size + Diet)
0.0 0.5 1.0 1.5 2.0
−1.0 −0.5 0.0 0.5
Slope Posterior
log($θ_w$)
$R^2$ ~ 2%
−5 −6
0 200 400
$R^2$ ~ 3%
−5 −6
0 200 400
$R^2$ ~ 2%
−5 −6
0 200 400
ASV Richness

b. Mean Pairwise Difference ($θ_π$)
Model
* $θ_π$ ~ PD
$θ_π$ ~ PD + (1 | Size)
$θ_π$ ~ PD + (1 | Size + Diet)
0.0 5.0e-4 1.0e-3 1.5e-3
-1000 −500 0 500
Slope Posterior
$θ_π$ (x1000)
$R^2$ ~ 2%
2.5 5.0 7.5
0 200 400
$R^2$ ~ 1%
2.5 5.0 7.5
0 200 400
$R^2$ ~ 2%
2.5 5.0 7.5
0 200 400
ASV Richness

c. Tajima’s D (TD)
Model
TD ~ PD
* TD ~ PD + (1 | Size)
TD ~ PD + (1 | Size + Diet)
0.0 0.5 1.0 1.5 2.0 2.5
−0.5 0.0 0.5 1.0
Slope Posterior
TD
$R^2$ ~ 8%
1 0 −1 −2
0 200 400
$R^2$ ~ 8%
1 0 −1 −2
0 200 400
$R^2$ ~ 10%
1 0 −1 −2
0 200 400
ASV Richness

d. Distance to SFS ($d_{SFS}$)
Model
log($d_{SFS}$) ~ PD
log($d_{SFS}$) ~ PD + (1 | Size)
* log($d_{SFS}$) ~ PD + (1 | Size + Diet)
0.0 0.5 1.0 1.5 2.0 2.5
−0.5 0.0 0.5 1.0
Slope Posterior
log($d_{SFS}$) *(-1)
$R^2$ ~ 7%
2.5 3.0 3.5 4.0 4.5 5.0
0 200 400
$R^2$ ~ 7 %
2.5 3.0 3.5 4.0 4.5 5.0
0 200 400
$R^2$ ~ 14%
estimate__
3 4 5
0 200 400
ASV Richness

e. Distance to θ trajectory ($d_θ$)
Model
* log($d_θ$) ~ PD
log($d_θ$) ~ PD + (1 | Size)
log($d_θ$) ~ PD + (1 | Size + Diet)
0.0 0.5 1.0 1.5 2.0
−0.5 0.0 0.5 1.0
Slope Posterior
log($d_θ$) *(-1)
$R^2$ ~ 4%
8 10 12
0 200 400
$R^2$ ~ 3%
8 10 12
0 200 400
$R^2$ ~ 5%
8 10 12
0 200 400
ASV Richness

f. Ratio θ ($r_θ$)
Model
* log($r_θ$) ~ PD
log($r_θ$) ~ PD + (1 | Size)
log($r_θ$) ~ PD + (1 | Size + Diet)
0.0 1.0 2.0
−0.5 0.0 0.5 1.0
Slope Posterior
log($r_θ$) *(-1)
$R^2$ ~ 11%
2 0 −2 −4
0 200 400
$R^2$ ~ 10%
2 0 −2 −4
0 200 400
$R^2$ ~ 12%
2.5 0.0 -2.5
0 200 400
ASV Richness

g. Fluctuations in θ ($f_θ$)
Model
log($f_θ$) ~ PD
log($f_θ$) ~ PD + (1 | Size)
* log($f_θ$) ~ PD + (1 | Size + Diet)
0.0 0.5 1.0 1.5 2.0
−0.5 0.0 0.5 1.0
Slope Posterior
log($f_θ$) *(-1)
$R^2$ ~ 6%
16 18 20
0 200 400
$R^2$ ~ 5%
16 18 20
0 200 400
$R^2$ ~ 8%
16 18 20
0 200 400
ASV Richness

### Figure S5

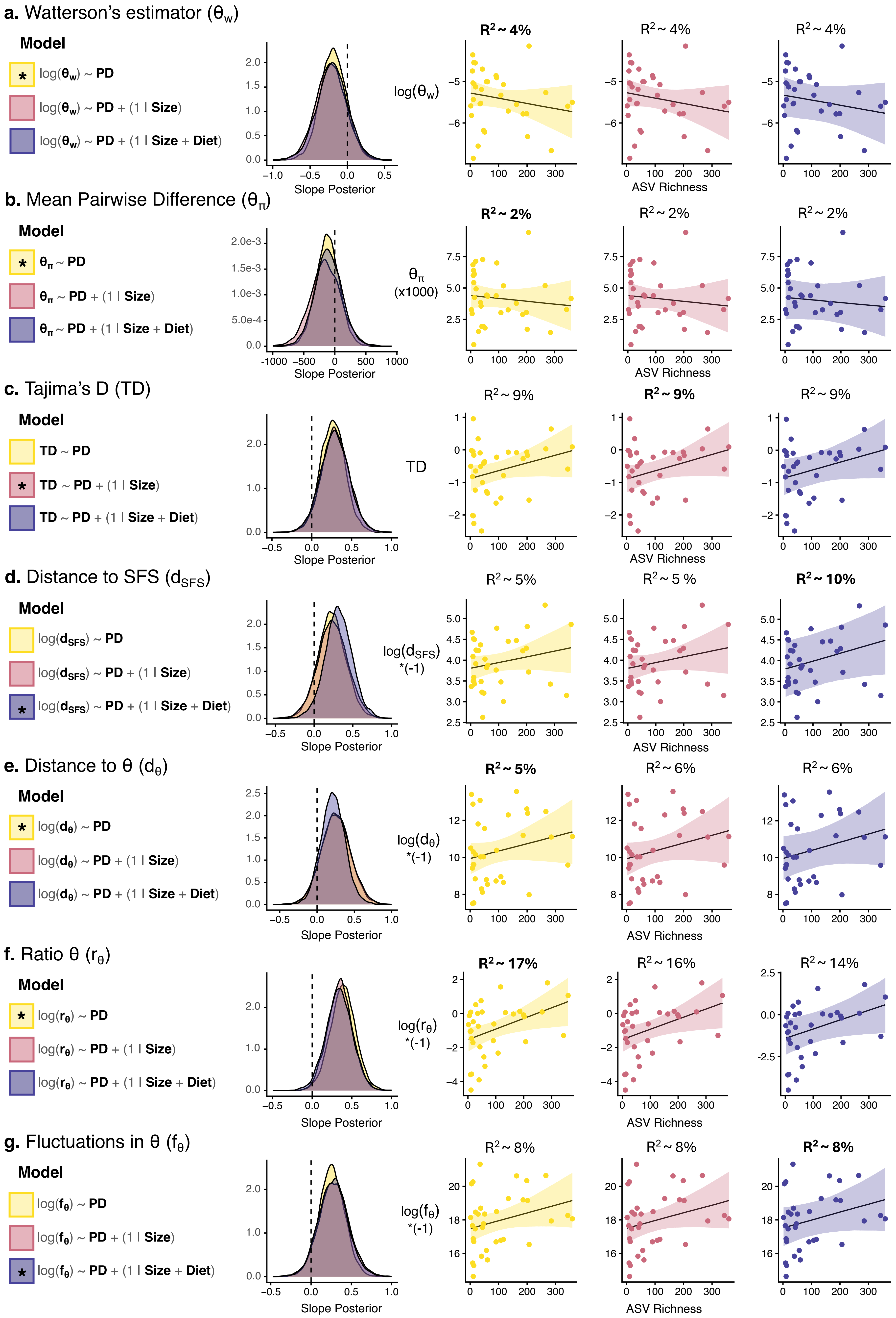

**a.** Watterson's estimator ($\theta_w$)
**Model**
* log($\theta_w$) ~ **PD**
log($\theta_w$) ~ **PD** + (1 | **Size**)
log($\theta_w$) ~ **PD** + (1 | **Size** + **Diet**)
2.0 1.5 1.0 0.5 0.0
−1.0 −0.5 0.0 0.5
Slope Posterior
log($\theta_w$)
**$R^2$ ~ 4%**
$R^2$ ~ 4%
$R^2$ ~ 4%
−5 −6
0 100 200 300
−5 −6
0 100 200 300
−5 −6
0 100 200 300
ASV Richness
**b.** Mean Pairwise Difference ($\theta_\pi$)
**Model**
* $\theta_\pi$ ~ **PD**
$\theta_\pi$ ~ **PD** + (1 | **Size**)
$\theta_\pi$ ~ **PD** + (1 | **Size** + **Diet**)
2.0e-3 1.5e-3 1.0e-3 5.0e-4 0.0
-1000 −500 0 500 1000
Slope Posterior
$\theta_\pi$ (x1000)
**$R^2$ ~ 2%**
$R^2$ ~ 2%
$R^2$ ~ 2%
7.5 5.0 2.5
0 100 200 300
7.5 5.0 2.5
0 100 200 300
7.5 5.0 2.5
0 100 200 300
ASV Richness
**c.** Tajima's D (TD)
**Model**
**TD** ~ **PD**
* **TD** ~ **PD** + (1 | **Size**)
**TD** ~ **PD** + (1 | **Size** + **Diet**)
2.0 1.0 0.0
−0.5 0.0 0.5 1.0
Slope Posterior
TD
$R^2$ ~ 9%
**$R^2$ ~ 9%**
$R^2$ ~ 9%
1 0 −1 −2
0 100 200 300
1 0 −1 −2
0 100 200 300
1 0 −1 −2
0 100 200 300
ASV Richness
**d.** Distance to SFS ($d_{SFS}$)
**Model**
log($d_{SFS}$) ~ **PD**
log($d_{SFS}$) ~ **PD** + (1 | **Size**)
* log($d_{SFS}$) ~ **PD** + (1 | **Size** + **Diet**)
2.0 1.5 1.0 0.5 0.0
−0.5 0.0 0.5 1.0
Slope Posterior
log($d_{SFS}$) *(-1)
$R^2$ ~ 5%
$R^2$ ~ 5 %
**$R^2$ ~ 10%**
5.0 4.5 4.0 3.5 3.0 2.5
0 100 200 300
5.0 4.5 4.0 3.5 3.0 2.5
0 100 200 300
5.0 4.5 4.0 3.5 3.0 2.5
0 100 200 300
ASV Richness
**e.** Distance to θ ($d_\theta$)
**Model**
* log($d_\theta$) ~ **PD**
log($d_\theta$) ~ **PD** + (1 | **Size**)
log($d_\theta$) ~ **PD** + (1 | **Size** + **Diet**)
2.5 2.0 1.5 1.0 0.5 0.0
−0.5 0.0 0.5 1.0
Slope Posterior
log($d_\theta$) *(-1)
**$R^2$ ~ 5%**
$R^2$ ~ 6%
$R^2$ ~ 6%
12 10 8
0 100 200 300
12 10 8
0 100 200 300
12 10 8
0 100 200 300
ASV Richness
**f.** Ratio θ ($r_\theta$)
**Model**
* log($r_\theta$) ~ **PD**
log($r_\theta$) ~ **PD** + (1 | **Size**)
log($r_\theta$) ~ **PD** + (1 | **Size** + **Diet**)
2.0 1.0 0.0
−0.5 0.0 0.5 1.0
Slope Posterior
log($r_\theta$) *(-1)
**$R^2$ ~ 17%**
$R^2$ ~ 16%
$R^2$ ~ 14%
2 0 −2 −4
0 100 200 300
2 0 −2 −4
0 100 200 300
2.5 0.0 -2.5
0 100 200 300
ASV Richness
**g.** Fluctuations in θ ($f_\theta$)
**Model**
log($f_\theta$) ~ **PD**
log($f_\theta$) ~ **PD** + (1 | **Size**)
* log($f_\theta$) ~ **PD** + (1 | **Size** + **Diet**)
2.0 1.0 0.0
−0.5 0.0 0.5 1.0
Slope Posterior
log($f_\theta$) *(-1)
$R^2$ ~ 8%
$R^2$ ~ 8%
**$R^2$ ~ 8%**
20 18 16
0 100 200 300
20 18 16
0 100 200 300
20 18 16
0 100 200 300
ASV Richness

### Figure S6

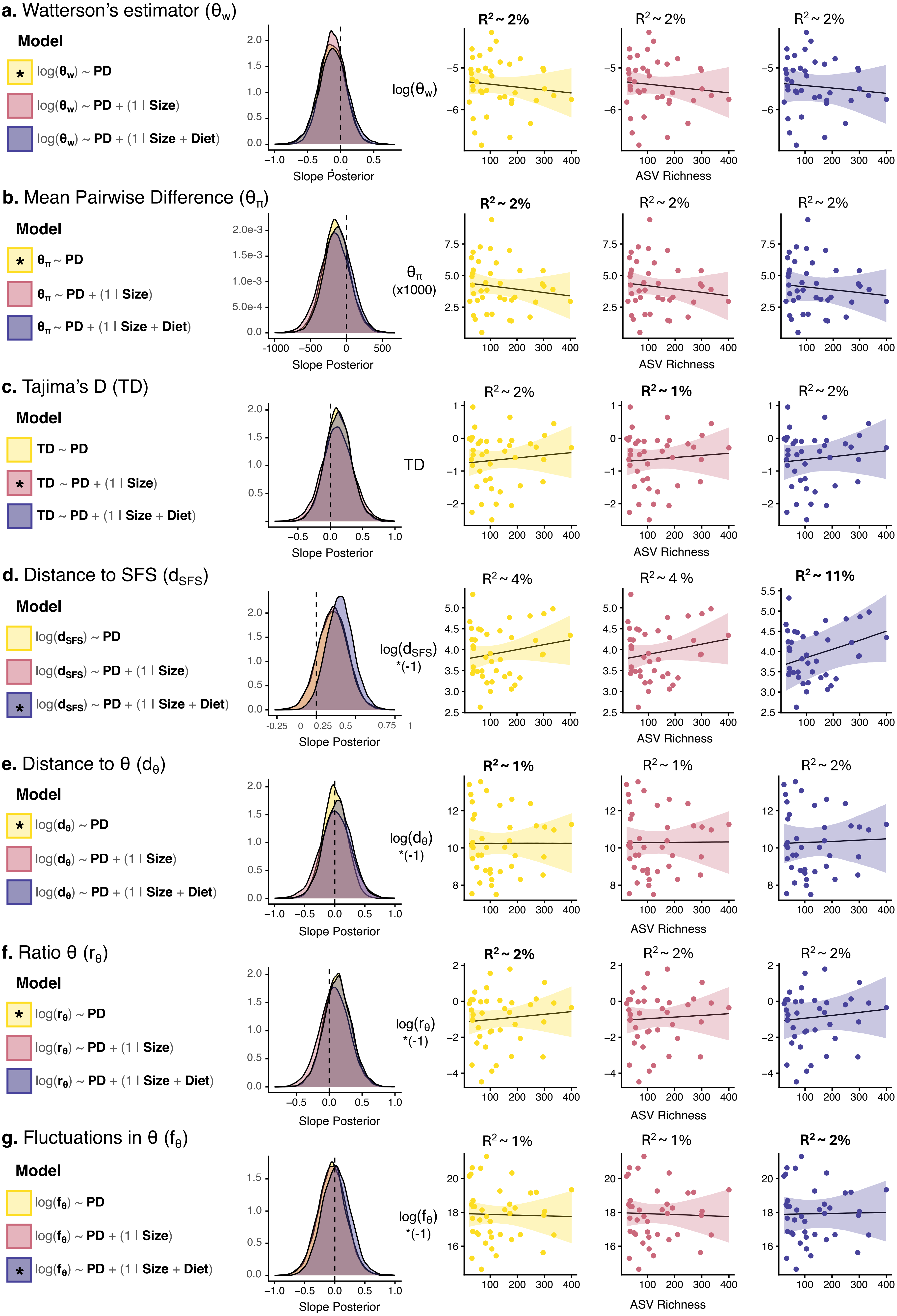

**a.** Watterson's estimator ($\theta_w$)
**Model**
* log($\theta_w$) ~ PD
log($\theta_w$) ~ PD + (1 | Size)
log($\theta_w$) ~ PD + (1 | Size + Diet)
2.0 1.5 1.0 0.5 0.0
−1.0 −0.5 0.0 0.5
Slope Posterior
log($\theta_w$)
**$R^2$ ~ 2%**
−5 −6
100 200 300 400
$R^2$ ~ 2%
−5 −6
100 200 300 400
ASV Richness
$R^2$ ~ 2%
−5 −6
100 200 300 400
**b.** Mean Pairwise Difference ($\theta_\pi$)
**Model**
* $\theta_\pi$ ~ PD
$\theta_\pi$ ~ PD + (1 | Size)
$\theta_\pi$ ~ PD + (1 | Size + Diet)
2.0e-3 1.5e-3 1.0e-3 5.0e-4 0.0
-1000 −500 0 500
Slope Posterior
$\theta_\pi$ (x1000)
**$R^2$ ~ 2%**
7.5 5.0 2.5
100 200 300 400
$R^2$ ~ 2%
7.5 5.0 2.5
100 200 300 400
ASV Richness
$R^2$ ~ 2%
7.5 5.0 2.5
100 200 300 400
**c.** Tajima's D (TD)
**Model**
TD ~ PD
* TD ~ PD + (1 | Size)
TD ~ PD + (1 | Size + Diet)
2.0 1.5 1.0 0.5
−0.5 0.0 0.5 1.0
Slope Posterior
TD
$R^2$ ~ 2%
1 0 −1 −2
100 200 300 400
**$R^2$ ~ 1%**
1 0 −1 −2
100 200 300 400
ASV Richness
$R^2$ ~ 2%
1 0 −1 −2
100 200 300 400
**d.** Distance to SFS ($d_{SFS}$)
**Model**
log($d_{SFS}$) ~ PD
log($d_{SFS}$) ~ PD + (1 | Size)
* log($d_{SFS}$) ~ PD + (1 | Size + Diet)
2.0 1.5 1.0 0.5 0.0
-0.25 0 0.25 0.5 0.75 1
Slope Posterior
log($d_{SFS}$) *(-1)
$R^2$ ~ 4%
5.0 4.5 4.0 3.5 3.0 2.5
100 200 300 400
$R^2$ ~ 4 %
5.0 4.5 4.0 3.5 3.0 2.5
100 200 300 400
ASV Richness
**$R^2$ ~ 11%**
5.5 5.0 4.5 4.0 3.5 3.0 2.5
100 200 300 400
**e.** Distance to θ ($d_\theta$)
**Model**
* log($d_\theta$) ~ PD
log($d_\theta$) ~ PD + (1 | Size)
log($d_\theta$) ~ PD + (1 | Size + Diet)
2.0 1.5 1.0 0.5 0.0
−1.0 −0.5 0.0 0.5 1.0
Slope Posterior
log($d_\theta$) *(-1)
**$R^2$ ~ 1%**
12 10 8
100 200 300 400
$R^2$ ~ 1%
12 10 8
100 200 300 400
ASV Richness
$R^2$ ~ 2%
12 10 8
100 200 300 400
**f.** Ratio θ ($r_\theta$)
**Model**
* log($r_\theta$) ~ PD
log($r_\theta$) ~ PD + (1 | Size)
log($r_\theta$) ~ PD + (1 | Size + Diet)
2.0 1.5 1.0 0.5 0.0
−0.5 0.0 0.5 1.0
Slope Posterior
log($r_\theta$) *(-1)
**$R^2$ ~ 2%**
2 0 −2 −4
100 200 300 400
$R^2$ ~ 2%
2 0 −2 −4
100 200 300 400
ASV Richness
$R^2$ ~ 2%
2 0 −2 −4
100 200 300 400
**g.** Fluctuations in θ ($f_\theta$)
**Model**
log($f_\theta$) ~ PD
log($f_\theta$) ~ PD + (1 | Size)
* log($f_\theta$) ~ PD + (1 | Size + Diet)
1.5 1.0 0.5 0.0
−1.0 −0.5 0.0 0.5 1.0
Slope Posterior
log($f_\theta$) *(-1)
$R^2$ ~ 1%
20 18 16
100 200 300 400
$R^2$ ~ 1%
20 18 16
100 200 300 400
ASV Richness
**$R^2$ ~ 2%**
20 18 16
100 200 300 400

### Figure S7

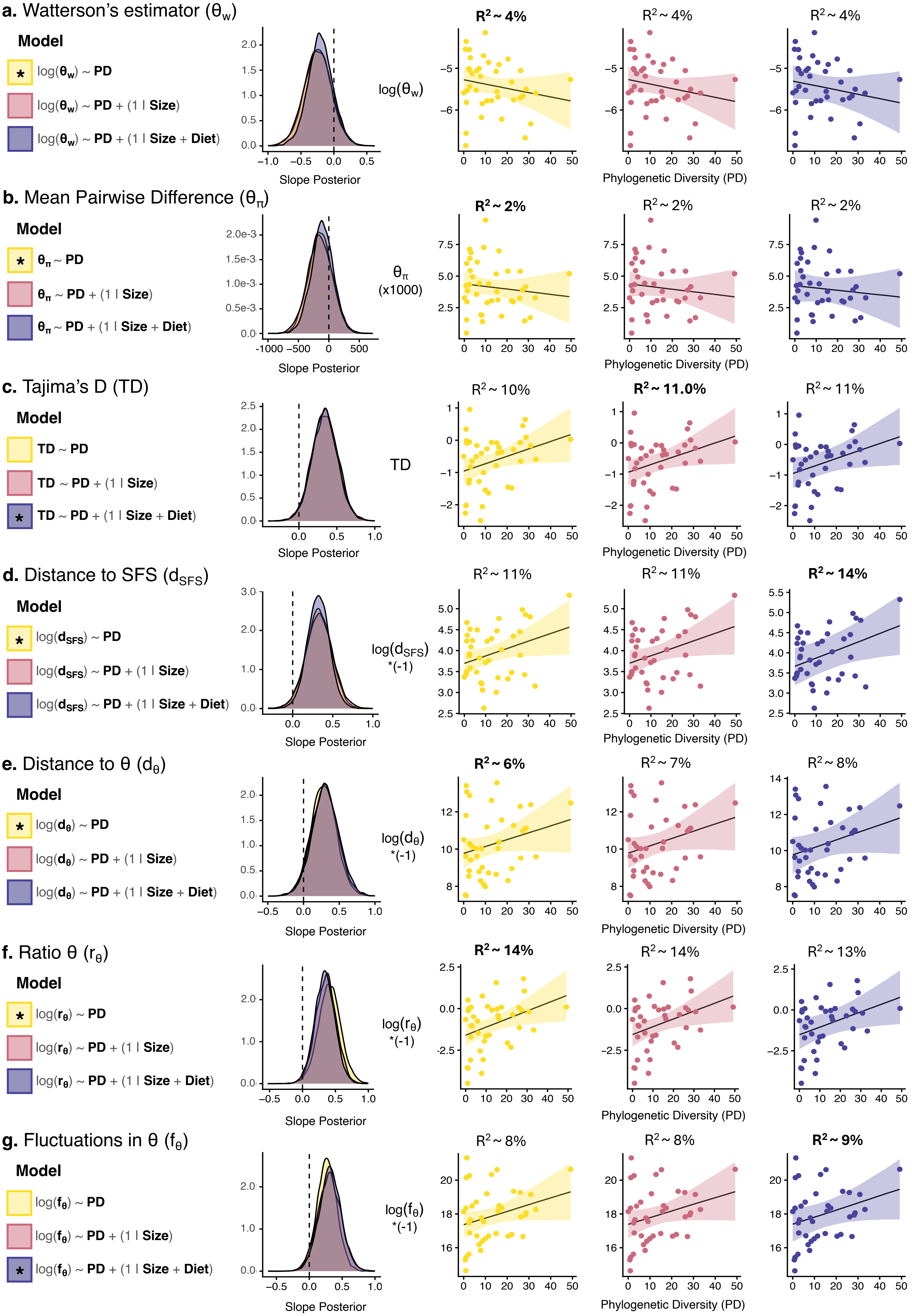

**a.** Watterson's estimator ($\theta_w$)
**Model**
* $\log(\theta_w)$ ~ **PD**
$\log(\theta_w)$ ~ **PD** + (1 | **Size**)
$\log(\theta_w)$ ~ **PD** + (1 | **Size** + **Diet**)
0.0 0.5 1.0 1.5 2.0
−1.0 −0.5 0.0 0.5
Slope Posterior
$\log(\theta_w)$
**$R^2$ ~ 4%**
−5 −6
0 10 20 30 40 50
$R^2$ ~ 4%
−5 −6
0 10 20 30 40 50
$R^2$ ~ 4%
−5 −6
0 10 20 30 40 50
Phylogenetic Diversity (PD)

**b.** Mean Pairwise Difference ($\theta_\pi$)
**Model**
* $\theta_\pi$ ~ **PD**
$\theta_\pi$ ~ **PD** + (1 | **Size**)
$\theta_\pi$ ~ **PD** + (1 | **Size** + **Diet**)
0.0 0.5e-3 1.0e-3 1.5e-3 2.0e-3
-1000 −500 0 500
Slope Posterior
$\theta_\pi$ (x1000)
**$R^2$ ~ 2%**
2.5 5.0 7.5
0 10 20 30 40 50
$R^2$ ~ 2%
2.5 5.0 7.5
0 10 20 30 40 50
$R^2$ ~ 2%
2.5 5.0 7.5
0 10 20 30 40 50
Phylogenetic Diversity (PD)

**c.** Tajima's D (TD)
**Model**
**TD** ~ **PD**
**TD** ~ **PD** + (1 | **Size**)
* **TD** ~ **PD** + (1 | **Size** + **Diet**)
0.0 0.5 1.0 1.5 2.0 2.5
0.0 0.5 1.0
Slope Posterior
TD
$R^2$ ~ 10%
−2 −1 0 1
0 10 20 30 40 50
**$R^2$ ~ 11.0%**
−2 −1 0 1
0 10 20 30 40 50
$R^2$ ~ 11%
−2 −1 0 1
0 10 20 30 40 50
Phylogenetic Diversity (PD)

**d.** Distance to SFS ($d_{SFS}$)
**Model**
* $\log(d_{SFS})$ ~ **PD**
$\log(d_{SFS})$ ~ **PD** + (1 | **Size**)
$\log(d_{SFS})$ ~ **PD** + (1 | **Size** + **Diet**)
0.0 1.0 2.0 3.0
0.0 0.5 1.0
Slope Posterior
$\log(d_{SFS})$ *(-1)
$R^2$ ~ 11%
2.5 3.0 3.5 4.0 4.5 5.0
0 10 20 30 40 50
$R^2$ ~ 11%
2.5 3.0 3.5 4.0 4.5 5.0
0 10 20 30 40 50
**$R^2$ ~ 14%**
2.5 3.0 3.5 4.0 4.5 5.0 5.5
0 10 20 30 40 50
Phylogenetic Diversity (PD)

**e.** Distance to θ ($d_\theta$)
**Model**
* $\log(d_\theta)$ ~ **PD**
$\log(d_\theta)$ ~ **PD** + (1 | **Size**)
$\log(d_\theta)$ ~ **PD** + (1 | **Size** + **Diet**)
0.0 0.5 1.0 1.5 2.0
−0.5 0.0 0.5 1.0
Slope Posterior
$\log(d_\theta)$ *(-1)
**$R^2$ ~ 6%**
8 10 12
0 10 20 30 40 50
$R^2$ ~ 7%
8 10 12
0 10 20 30 40 50
$R^2$ ~ 8%
8 10 12 14
0 10 20 30 40 50
Phylogenetic Diversity (PD)

**f.** Ratio θ ($r_\theta$)
**Model**
* $\log(r_\theta)$ ~ **PD**
$\log(r_\theta)$ ~ **PD** + (1 | **Size**)
$\log(r_\theta)$ ~ **PD** + (1 | **Size** + **Diet**)
0.0 1.0 2.0
−0.5 0.0 0.5 1.0
Slope Posterior
$\log(r_\theta)$ *(-1)
**$R^2$ ~ 14%**
-2.5 0.0 2.5
0 10 20 30 40 50
$R^2$ ~ 14%
−2.5 0.0 2.5
0 10 20 30 40 50
$R^2$ ~ 13%
−2.5 0.0 2.5
0 10 20 30 40 50
Phylogenetic Diversity (PD)

**g.** Fluctuations in θ ($f_\theta$)
**Model**
$\log(f_\theta)$ ~ **PD**
$\log(f_\theta)$ ~ **PD** + (1 | **Size**)
* $\log(f_\theta)$ ~ **PD** + (1 | **Size** + **Diet**)
0.0 1.0 2.0
−0.5 0.0 0.5 1.0
Slope Posterior
$\log(f_\theta)$ *(-1)
$R^2$ ~ 8%
16 18 20
0 10 20 30 40 50
$R^2$ ~ 8%
16 18 20
0 10 20 30 40 50
**$R^2$ ~ 9%**
16 18 20
0 10 20 30 40 50
Phylogenetic Diversity (PD)
